# A multimodal spatial “mechanomics” reveals ECM and vascular heterogeneity in explanted human failing hearts

**DOI:** 10.64898/2026.12.09.772745

**Authors:** Yaqing Huang, Colter Oroke, Connor Amelung, Ryan Gross, Gabriel Esmailian, Alejandro Alvarez Lobo, Dawn E. Bowles, Sharon Gerecht

## Abstract

Fibrotic remodeling alters failing-heart mechanics unevenly, creating numerous interfaces between scar and myocardium with dynamic cellular and molecular changes, complicating mechanistic studies. Directly correlating local stiffness with cell-type-specific signaling offers a new avenue to resolve this complexity but remains challenging in human samples due to limited technical and clinical access. Here we developed a multiscale spatial mechanomics framework for flash-frozen explanted human failing hearts via integrating atomic force microscopy, multiplexed immunofluorescence, histology, and single-nucleus (sn-) spatial transcriptomics. We focused on the chronic peri-infarct border zone, defined by distinct histological features, to enable mechanistic investigation. By co-registering all modalities into a unified histological coordinate frame, we generated a spatially resolved mechano-transcriptomic map of the diseased human heart. We observed non-monotonic mechanical remodeling at the forefront of fibrotic expansion, where a transitional zone was softer than both viable myocardium and mature fibrosis. Integration across macro- and micro-regional levels showed that stiffness tracked fiber organization rather than collagen abundance, a relationship reproduced in four additional ischemic cardiomyopathy failing hearts. In addition, cell-type-resolved analysis linked local stiffness to vascular dysfunction and identified a type I interferon response in endothelial cells as a stiffness-sensitive program. Lastly, incorporating an in vitro model into the workflow validated that matrix stiffening suppresses endothelial interferon response through YAP, establishing a route from in situ mechano-transcriptomic correlation to a tested mechanism. Together, this framework enables integrated analysis of matrix architecture, tissue mechanics, and cellular signaling directly in explanted human failing hearts and supports the identification and experimental testing of disease-relevant mechanobiological hypotheses.

## Introduction

Tissue mechanics are highly dynamic and continuously changing (1–5). Numerous studies have shown that organs such as the heart progressively stiffen during development and aging (6, 7). Beyond these physiological processes, pathological conditions such as fibrosis and tumorigenesis are also characterized by pronounced alterations in tissue mechanics (3–5). For example, heart failure, a leading cause of morbidity and mortality worldwide, is typically accompanied by pathological fibrotic remodeling and abnormal mechanical changes (8–10). Fibrotic extracellular matrix (ECM) formation leads to several-fold changes in tissue passive mechanics, resulting in cellular and tissue dysfunction (11). Moreover, a positive feedback loop between elevated stiffness and pro-fibrotic signaling exacerbates disease progression (12). Targeting mechanosensing pathways in cardiac fibroblasts has shown therapeutic potential, highlighting the importance of mechanobiology in understanding and treating cardiac diseases (12). Thus, a deeper understanding of mechanobiological regulation is critical not only for elucidating fundamental pathophysiological mechanisms but also for guiding the development of novel therapeutic strategies.

Spatiotemporal characterization of interactions between the local mechanical environment and biochemical signaling across multiple scales will improve our understanding of mechanobiology (13, 14). With the growing recognition of spatial complexity in hearts, mechanistic studies now distinguish between diseased and remote regions (15). Among these regions, the ischemic border zone is of particular interest and is described as myocardial tissue adjacent to an acute infarct that may remain salvageable (16). With advances in clinical interventions, more patients survive acute myocardial infarction (17), and the peri-infarct interfaces subsequently available for study often reflect a complex history of chronic injury, remodeling, and treatment, making their identification and characterization challenging (15). Despite these challenges and confounding factors, the juxtaposition of surviving myocardium, remodeled ECM, and diverse cellular states makes this interface a compelling setting for investigating local mechanical–molecular relationships.

Resolving these relationships requires measurements that capture heterogeneity at the scale of tissue architecture and cellular neighborhoods. Current mechanical measurements often treat the heart as a largely homogeneous organ (13). Commonly used methods such as acoustic radiation force impulse imaging, magnetic resonance elastography, and shear wave elastography provide regional bulk stiffness estimates with limited resolution, thereby restricting their ability to correlate cellular signaling with local mechanical properties (13). High-resolution mechanical testing, such as atomic force microscopy (AFM), enables mapping tissue stiffness at the micro- to nanoscale (18). In parallel, spatial multi-omics can resolve cell heterogeneity and molecular signaling while preserving tissue architecture. Recent studies have begun to integrate mechanical information with spatial molecular measurements in situ. For example, computationally inferred cellular junctional tension has been integrated with single-cell spatial transcriptomics in the developing mouse embryo (1), whereas micro–finite element–simulated strain fields have been aligned with spatial transcriptomic measurements during bone fracture repair (19). These pioneering approaches, however, derive mechanics indirectly either through computational force inference or biophysical simulation, rather than directly measuring passive material stiffness. Because explanted human hearts reflect accumulated disease and remodeling histories, accurately characterizing their spatial heterogeneity is essential for interpreting findings in a clinically relevant context. Therefore, combining direct measurements of local ECM architecture and tissue mechanics with molecular signaling at single-cell resolution is preferred for studying diseased human hearts.

Here, we leverage AFM-based mechanical mapping, single-cell-resolution spatial transcriptomics, and multiplexed immunofluorescence to establish an in vivo spatial multimodality mechanomics platform that maximizes the information extracted from scarce fresh clinical specimens. We apply this platform to the fresh myocardium specimens from patients with end-stage ischemic cardiomyopathy, enabling direct interpretation of clinically relevant disease architecture across the interface between fibrotic and relatively preserved myocardium. By co-registering local tissue mechanics with spatially resolved cellular signaling, we show how mechanical properties and cell state co-vary across a fibrotic maturation gradient. Using the spatial progression from compact cellular regions to mature fibrous regions as a proxy for remodeling stage, we identify a non-monotonic mechanical landscape where the transitional region between these states is significantly softer. Spatial transcriptomics identifies this transitional region as an early, actively remodeling ECM niche, with a localized endothelial interferon (IFN) response within the same mechanically soft microenvironment. In vitro experiments using dynamically stiffening hydrogels further show that increasing matrix stiffness transiently suppresses endothelial IFN activation during an early responsive phase, supporting a causal role for mechanical changes in regulating endothelial IFN signaling. Together, these findings project a spatiotemporally organized relationship between tissue mechanics and endothelial signaling during cardiac fibrotic remodeling. More broadly, our multimodal mechanomics platform provides a generalizable framework for probing mechanobiology in situ.

## Results

### Build a multiscale spatial mechanomics framework for explanted human failing hearts

To probe the reciprocal relationship between local mechanics and cellular state in explanted human failing hearts, we developed a multimodality mechanomics platform that co-registers directly measured tissue stiffness with single-cell spatial transcriptomics and multiplexed imaging on the same or adjacent tissue sections (**Fig. 1**). Single-cell-resolution signaling is captured using the Trekker Slide-tag technique, and mechanics are measured by AFM. We selected AFM not only for its spatial resolution but also for its dynamic stiffness-mapping capability: we acquired both static indentation and microrheology-based measurements, providing a comprehensive view of tissue material properties across elastic and viscoelastic regimes. After mechanical profiling, the same or adjacent sections are fixed and stained for immunofluorescence markers, collagen reflectance, and histology (H&E), then imaged to enable multimodality integration.

**Figure 1.**
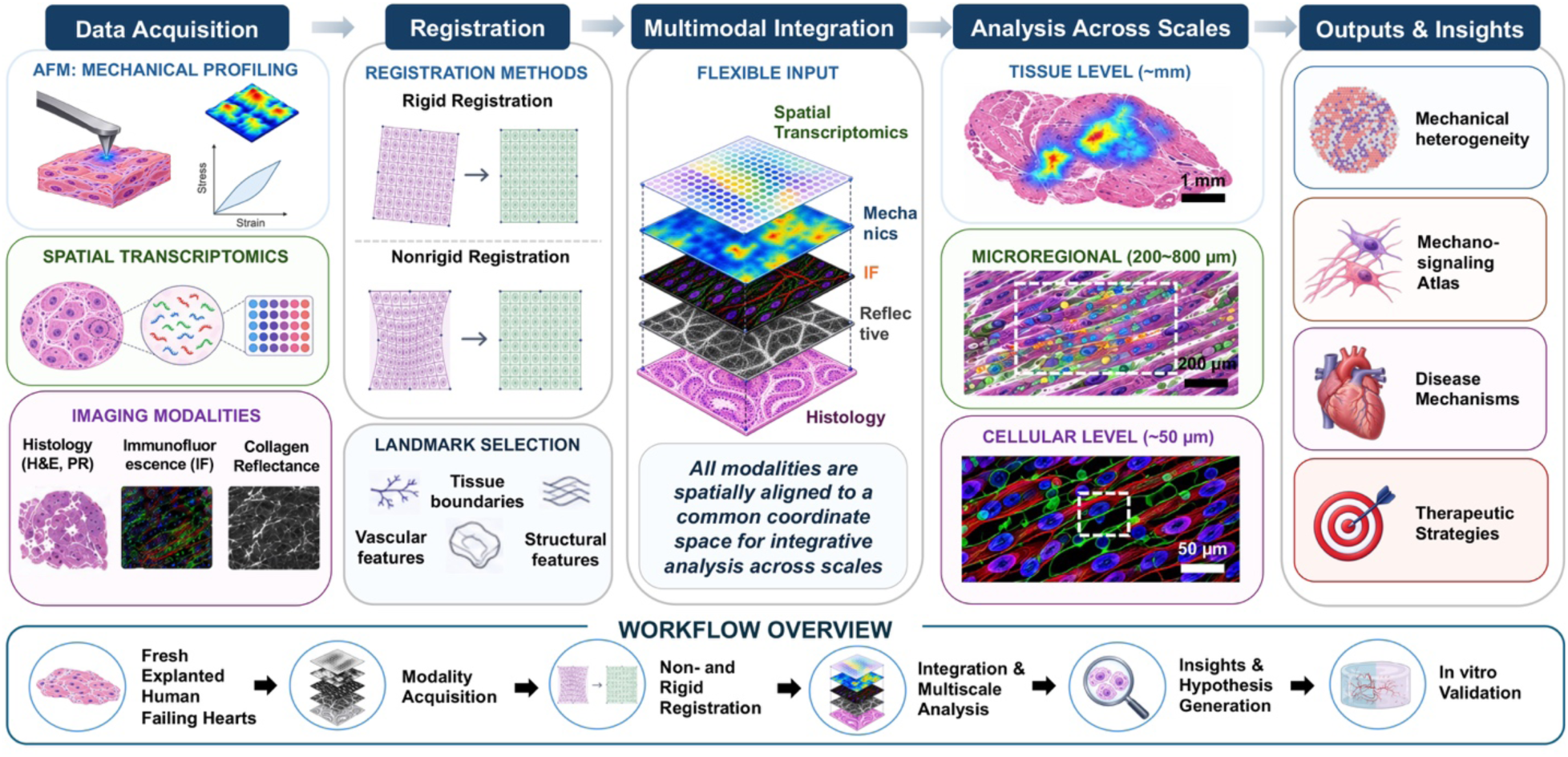
Schematic of Spatial “Mechanomics” Platform. **(1) Data acquisition.** Fresh-frozen explanted myocardial specimens are cryo-sectioned and profiled using atomic force microscopy (AFM) to characterize local mechanical properties through dynamic force mapping and static indentation, together with spatial transcriptomics and complementary imaging modalities, including histology, immunofluorescence, and collagen reflectance imaging. (**2**) **Registration.** Multimodal datasets are spatially aligned using sequential rigid and nonrigid registration based on anatomical landmarks, including tissue boundaries, vascular features, and other structural features. (**3**) **Multimodal integration.** Spatial transcriptomic, AFM mechanical, immunofluorescence, collagen reflectance, and histological data are integrated within a common spatial coordinate system, enabling direct spatial correspondence between tissue mechanics, molecular states, and tissue architecture. (**4**) **Analysis across scales.** Integrated datasets are interrogated hierarchically across scales, including tissue (∼mm), microregional (200-800 µm), and cell-type-specific mechanical neighborhoods (50-200 µm). (**5**) **Output and biological insights.** Multiscale analyses map mechanical heterogeneity to spatial gene programs and tissue architecture, identify mechanobiological interfaces and associated cell states, reveal mechanisms underlying fibrosis and infarct remodeling, and nominate candidate pathways and spatial regions for subsequent mechanistic interrogation (Created with PowerPoint; icons were generated by ChatGPT or BioRender).

To achieve fine-resolution integration, the resulting modalities are co-registered into a common coordinate space using cellular and tissue landmarks such as vascular features and tissue boundaries. The system supports both rigid and non-rigid (deformable) registration, which can be combined to accommodate tissue warping and thickness differences across imaging rounds. Because each modality is acquired at high resolution, the co-registered data support integrated analysis across scales, from tissue (∼mm) through microregional (∼200-800 µm) to cell-type-resolved mechanical neighborhoods (50-200 µm), with analytical confidence scaling to the resolution of the underlying measurement. By design, the platform accommodates flexible input modalities, registration strategies, and output scales, enabling extraction of biological insight at the scale appropriate to each question. Together, this design captures spatial associations between mechanics and signaling in preserved tissue architecture directly in explanted human myocardium while generating hypotheses for causal testing in controlled models.

### Spatial mechanomics reveals a non-monotonic mechanical landscape at the forefront of fibrosis in human failing hearts

Cardiovascular disease is the leading cause of death, and heart failure is commonly accompanied by fibrosis. Nevertheless, antifibrotic therapies have produced inconsistent results, suggesting that fibrotic progression is more complex than currently appreciated and requires better understanding. Therefore, we applied the framework to the interface between fibrotic and relatively preserved myocardium in explanted hearts from patients with end-stage ischemic cardiomyopathy. The ischemic border zone is a region at the forefront of fibrotic expansion that may be salvageable in the early phase of ischemia (20, 21). As a strong candidate target for pharmacologic or cell-based therapies, this region’s mechanical and cell-state dynamics are of particular interest. Resolving how local mechanics and cell state co-vary there bears directly on both fibrotic progression and therapeutic strategy.

H&E imaging revealed visually distinct tissue architecture across this region (**Fig. 2A**). Based on the clearly cellular versus fibrous structure, we annotated three zones: Cellular, Fiber, and an intervening Transitional zone. Pathology segmentation confirmed that the Transitional zone had the highest nuclear density, the lowest eosinophilic fraction, and the greatest clear-space fraction of the three zones, while cardiomyocyte-size approximation identified the largest cardiomyocyte cross-sectional area in the Cellular zone (**Fig. 2A & B**). Together, these features indicate that the Transitional zone is neither myocyte-dense nor fully fibrotic, consistent with a state in which myocardium has been replaced by extracellular matrix that has not yet matured.

**Figure 2.**
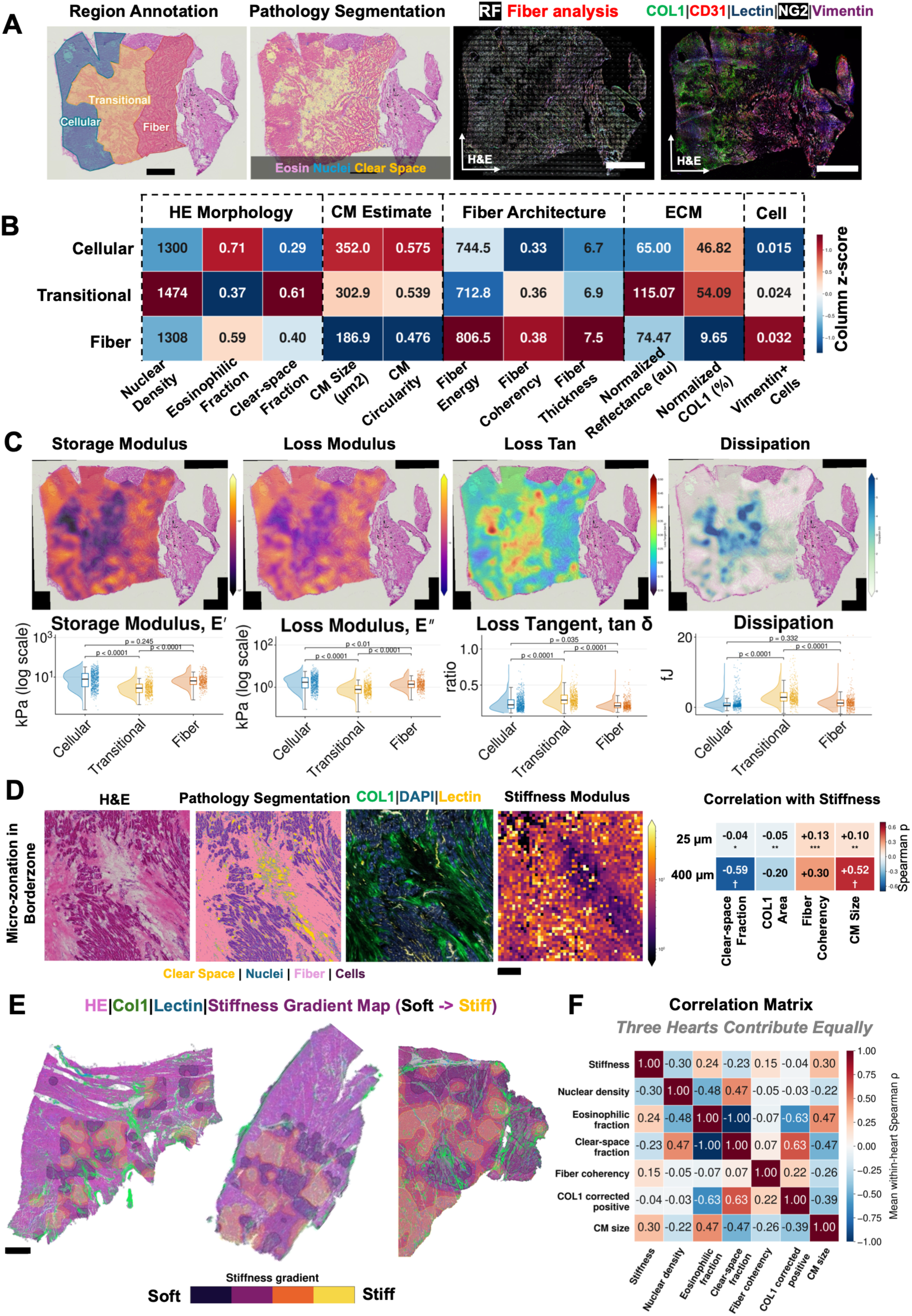
Spatial mechanomics of the border zone defines a softening transitional region. (A) Co-registered H&E region annotation, pathology segmentation, collagen reflectance (RF) fiber analysis, and multiplexed IF (COL1, CD31, lectin, NG2, vimentin). Scale bar: 2000 µm. (B) Regional quantification of H&E morphology (nuclear density/mm^2^ and fraction), cardiomyocyte (CM) estimates (area µm^2^ and circularity), fiber architecture (thickness µm, energy and coherency a.u.), ECM abundance (normalized intensity a.u., normalized COL1 % of non-clear-space), and vimentin⁺ non-myocytes (fraction). Values shown are zone summaries, and color indicates column z-score. (C) Microrheology maps and regional distributions of storage modulus (E′), loss modulus (E″), loss tangent (tan δ), and dissipation (fJ) (n = 747 Cellular, 551 Transitional, and 474 Fiber measurements; ANOVA). (D) Micro-zonation in borderzone heart tissue illustration and spearman correlation analysis of stiffness with tissue features at individual AFM measurement (25um, n = 2,662 curves, *, p<0.05, **, p<0.01, ***, p<0.001) and regional level (400um, n = 15, each contains >25 valid AFM curves, +, p<0.05). Scale bar: 200 µm. (E) H&E, COL1, and lectin overlaid with stiffness-gradient maps in three additional ICM hearts. Scale bar: 1,000 µm. (F) Spearman correlation matrix of stiffness and tissue features in 800 µm bins, shown as the mean within-heart ρ with each heart weighted equally (n = 3 hearts, 15–24 bins per heart, each contains > 25 AFM valid curves).

This interpretation was reinforced by co-registering collagen-reflectance analysis and multiplexed immunofluorescence. Structure-tensor analysis of the reflectance signal showed that the Fiber zone had the highest fiber energy, coherency, and thickness, indicating a more organized, mature matrix (**Fig. 2A, B**). Vimentin⁺ non-myocytes increased from the Cellular to the Transitional to the Fiber zone, consistent with increasing mesenchymal remodeling (**Fig. 2B**). In contrast, collagen abundance, measured as reflectance intensity and COL1-positive area normalized to tissue area, peaked in the Transitional zone (**Fig. 2B**). This dissociation between collagen abundance and fiber organization indicates that matrix deposition and alignment are spatially uncoupled, which may contribute to the tissue microenvironment in different manners.

Dynamic mechanical profiling directly reflected this immature organization. Microrheology revealed that the Transitional zone had lower storage and loss moduli than both the Cellular and Fiber zones, accompanied by a higher loss tangent and greater energy dissipation (**Fig. 2C and Supplementary Fig. 1**). The Transitional zone therefore occupies a distinct mechanical state: the softest and least elastic point along the remodeling axis, yet the most dissipative. This viscoelastic signature is consistent with an immature, incompletely crosslinked matrix (22, 23).

To test whether the mechano-zonation persists at the micro-scale, we performed a point-by-point microrheological mapping on an additional border zone tissue (**Fig. 2D**). Regions with the lowest storage modulus colocalized with areas of more open space. Integration with imaging modalities confirmed the negative correlation between stiffness and clear-space fraction (−0.59) and positive correlation with estimated cardiomyocyte size (0.52). Fibril coherency, again, tracked with stiffness positively (0.30), whereas COL1 area holds a negative association (−0.20). The consistency between point-level, micro-regional, and macro-regional supports the interpretability of multiscale integration.

Beyond the border zone, we profiled left ventricular tissue from three additional patients with end-stage ischemic cardiomyopathy without a precisely identified location for mechanical and histological analysis. Although H&E staining of these sections did not show clear macro-regional variation, micro-regional heterogeneity was evident in both mechanics and collagen deposition (**Fig. 2E**). Correlation analysis in 800 µm bins, with each heart weighted equally, showed trends consistent with the border zone (**Fig. 2F**). Stiffness correlated positively with cardiomyocyte size (mean within-heart ρ = 0.30), eosinophilic fraction (0.24), and fiber coherency (0.15). It correlated negatively with nuclear density (−0.30) and clear-space fraction (−0.23), the features that define the Transitional zone. In contrast, COL1-positive area was weakly associated with stiffness (ρ = −0.04).

Overall, combining dynamic mechanical profiling with tissue-pathology analysis revealed a non-monotonic mechanical landscape across the fibrotic remodeling front. The Transitional zone is softer than both flanking zones and is characterized by abundant but comparatively poorly organized ECM. Moreover, the lack of association between collagen abundance and stiffness indicates that collagen quantity alone does not set local tissue mechanics. Consequently, understanding this mechanical landscape requires shifting our focus from bulk collagen content to the localized transcriptional activity associated with ECM assembly and crosslinking.

### Macroregional integration of stiffness and transcriptomics suggests that the soft transitional zone exhibits the highest ECM transcriptional activity

To examine how this mechanical heterogeneity relates to cell signaling, we performed spatial transcriptomics on an adjacent section of the border zone (heart 1, clinical information in **Supplementary Table 1**), selected for its well-defined regional architecture and visible fibrous structure. After quality control, 24,554 nuclei were mapped into the H&E coordinate space (**Supplementary Fig. 2**). Using canonical markers (24–26), we identified the expected cardiac cell populations, including cardiomyocytes, fibroblasts, endothelial cells, mural cells, immune cells, and a few neuronal cells (**Supplementary Fig. 2**). Registering cell types onto the H&E using STalign achieved high concordance between imaging- and transcriptionally-defined cell types, supported by low Jensen–Shannon divergence between the two compositional distributions (**Supplementary Fig. 2E, F**).

Regional cell distribution and spatial neighborhood enrichment revealed an anatomically coherent cardiac architecture (**Fig. 3A, B and Supplementary Fig. 2A, B**). Cardiomyocytes localized predominantly to the Cellular zone, with cardiomyocytes as their nearest neighbors, consistent with preserved muscle structure (**Fig. 3B, C**). Fibroblasts increased from the Cellular to the Transitional and Fiber zones (**Fig. 3B**), consistent with the increased vimentin⁺ cells seen by imaging (**Fig. 2B**). Macrophages were most abundant in the Transitional zone, indicating an inflammatory component at the remodeling front (**Fig. 3B**). The top spatially autocorrelated genes, including RYR2, TNNT2, POSTN, MYH11, PTPRC, and NPPB, were predominantly cell-type identity markers, confirming that the major cardiac populations occupy spatially distinct territories (**Supplementary Fig. 2G**). Furthermore, inferred ligand–receptor analysis revealed zone-specific signaling programs (**Supplementary Fig. 3C–E**). Calcium signaling (NCAM1–CACNA1C, CALM1/2–CACNA1C) was the top enriched program in the Cellular zone, whereas cell–ECM interactions dominated the Transitional and Fiber zones. Notably, the Transitional zone was defined by active ECM–integrin engagement, including COL4A4–ITGA1, COL4A3–ITGA1, COL5A1–ITGA1, and COL4A4–ITGAV. However, the Fiber zone shifted toward stable adhesion signaling (CNTN4–PTPRG, DCN–EGFR).

**Figure 3.**
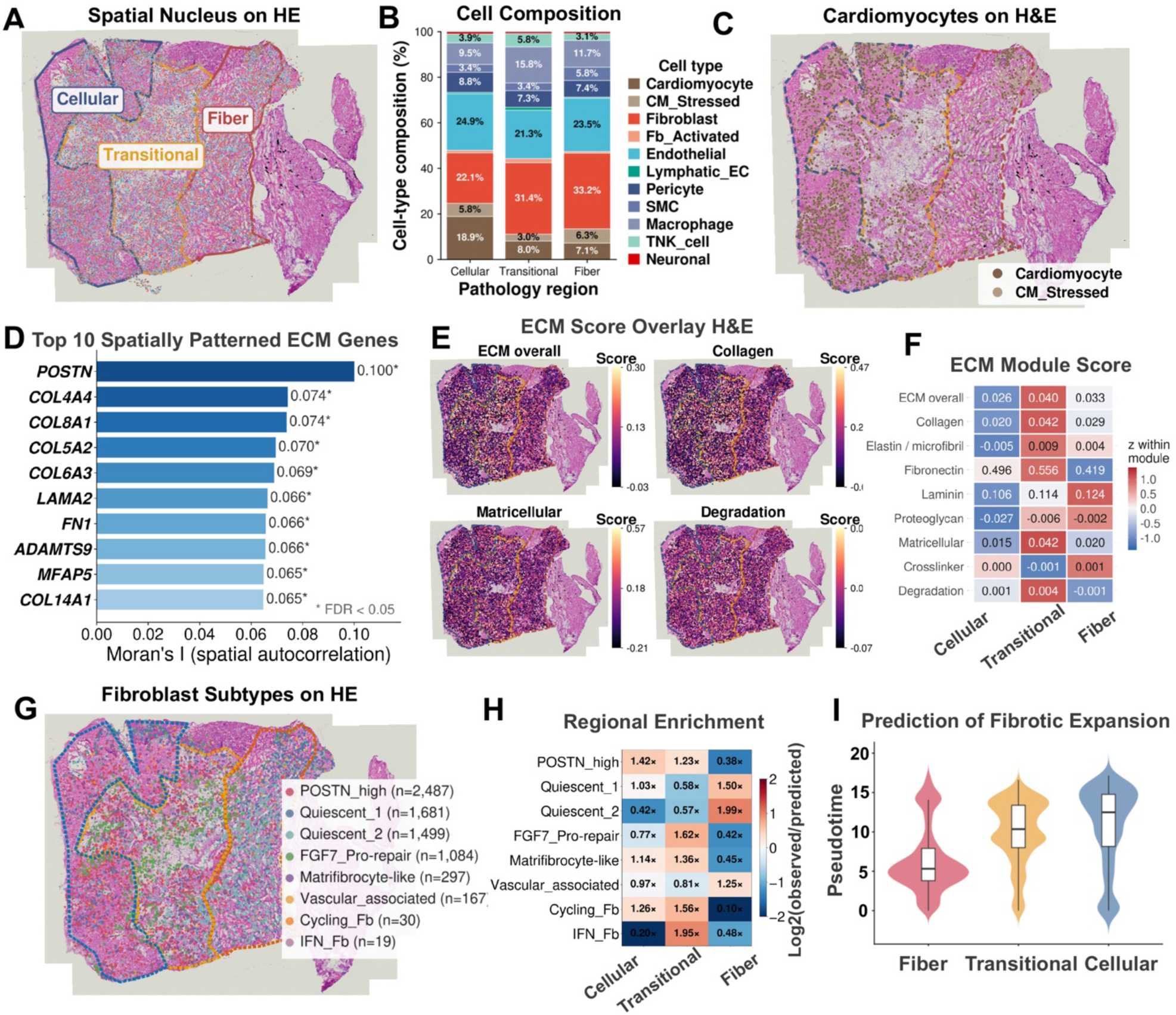
Interfacing spatial mechanical profiling and transcriptomics reveals that softening transitional zone is highly ECM active. (A) Spatially mapped nuclei registered onto H&E with regional annotation. (B) Cell-type composition across regions. (C) Cardiomyocytes mapped onto H&E. (D) Top 10 spatially patterned ECM genes ranked by Moran’s I (*FDR < 0.05, BH-adjusted). (E) ECM module scores (overall, collagen, matricellular, degradation) overlaid on H&E and (F) regional mean module scores, color indicates z-score within module. (G) Fibroblast subtypes mapped onto H&E and (H) their regional enrichment (observed/expected under independence, log₂ ratio). (I) Fibroblast pseudotime by region, rooted in quiescent fibroblasts.

Given the dominance of cell–ECM signaling, we next mapped ECM transcriptional activity across zones. Spatial autocorrelation identified POSTN (Moran’s I = 0.100) and COL4A4 (0.074) as the most spatially structured ECM genes (**Fig. 3D**). Both proteins are upregulated in the early phase of cardiac infarction and are critical for ECM remodeling (27, 28). Both localized to the interface between intact cellular tissue and the transitional fibrous region, overlapping with COL1 staining **(Fig. 2A and Supplementary Fig. 4),** consistent with active collagen remodeling at this front. Overlaying ECM-category module scores on the H&E highlighted the same interfacial enrichment (**Fig. 3E**). Regional quantification confirmed that the Transitional zone carried the highest overall ECM transcriptional activity and led most major subprograms, including collagen, fibronectin, matricellular, elastin/microfibril, and matrix-degradation programs (**Fig. 3F**). Together, these results identify the Transitional zone as the most transcriptionally ECM-active region.

As the principal producers of ECM, fibroblasts were among the dominant populations across all three zones (**Fig. 3B**). Sub-clustering resolved eight fibroblast subtypes defined by marker expression (29, 30) (**Supplementary Fig. 5A, B**). Moreover, the distribution of distinct fibroblast subtypes was highly spatially organized (**Fig. 3G, H**). Activated and ECM-associated subtypes such as cycling, matrifibrocyte-like, and POSTN-high fibroblasts were enriched in the Cellular and Transitional zones with closer spatial locations shared with Cardiomyocytes (**Supplementary Fig. 5C)**, whereas quiescent fibroblasts dominated the Fiber zone (**Fig. 3H**). Notably, interferon-responsive (IFN_Fb) and FGF7_Pro-repair fibroblast subtypes were strongly and specifically enriched in the Transitional zone, suggesting additional immune and healing related signature (31). Pathway enrichment reinforced this organization: Transitional fibroblasts were enriched for epithelial–mesenchymal transition and ECM–receptor interaction, whereas Fiber fibroblasts shifted toward more structural, quiescent programs (**Supplementary Fig. 5D&E**). The arrangement of activated fibroblasts at the cellular–fiber interface to a quiescent, structural state within mature fiber is consistent with the reported fibroblast phenotype observed in cardiac fibrosis (30). Pseudotime analysis rooted in quiescent fibroblasts ordered fibroblast states from the Fiber through the Transitional to the Cellular zone (**Fig. 3I**), showing correspondence between inferred state ordering and spatial location without establishing a temporal sequence.

Taken together, integrating regional mechanical profiling with transcriptomics reveals that the soft Transitional zone harbors the most active ECM transcriptional programs, reinforcing the deposition–maturation decoupling observed at the protein and structural levels. The convergent mechanical, structural, and transcriptional signatures suggest an association between local tissue, compliance, and ECM transcriptional activity. This unique microenvironment therefore prompts investigating how localized mechanical compliance drives intracellular signaling during active remodeling.

### Microregionlevel integration of stiffness and transcription independently reveals stiffness-driven cell signaling from zone identity

To resolve how local stiffness relates to cell signaling at finer resolution, we applied our mechanomics platform to individual ROIs using AFM static-indentation mode to increase the mapping speed (**Fig.1**). Briefly, we profiled four serial sections by contact-mode AFM indentation mapping to increase total coverage. Stiffness maps from each section were registered to the H&E by anchoring the corresponding AFM bright-field images to landmarks in the tissue, followed by post-registration quality control (**Fig. 4A & Supplementary Fig 6**). To accommodate tissue deformation introduced during sectioning, handling, and staining, a non-rigid registration using thin-plate-spline (TPS) is adopted and compared to rigid Affine transformation. TPS outperformed Affine in all registration metrics, and all registration errors are below the z-distance between furthest slides (**Supplementary Fig. 6 & Supplementary Table 5**). After quality filtering, landmark registration, and per-probe normalization, 117,155 measured locations were assigned a relative stiffness score (**Fig. 4B**). Co-registration with H&E, reflectance imaging, and spatial transcriptomics resolved tissue architecture at the cell–matrix interface (**Fig. 4C & Supplementary Video 1-3**). Within the Fiber zone, organized ECM fibers carried higher stiffness scores than the surviving cell islands embedded within them, whereas the thin pericellular matrix of the Transitional zone remained comparatively soft (**Fig. 4C**). This micro-regional observation is consistent with the regional microrheology, reinforcing that transitional matrix is deposited but not yet mechanically matured. At the microregional scale (400 µm bins), stiffness correlated positively with fiber alignment (Spearman ρ = 0.32, n = 192 bins) and fiber energy (ρ = 0.27), indicating that local stiffness tracks matrix organization rather than deposition alone (**Fig. 4D**). These observations mechanically echo the deposition–alignment dissociation seen by imaging (**Fig. 2**) and the enriched ECM transcriptional activity in the soft Transitional zone (**Fig. 3**).

**Figure 4.**
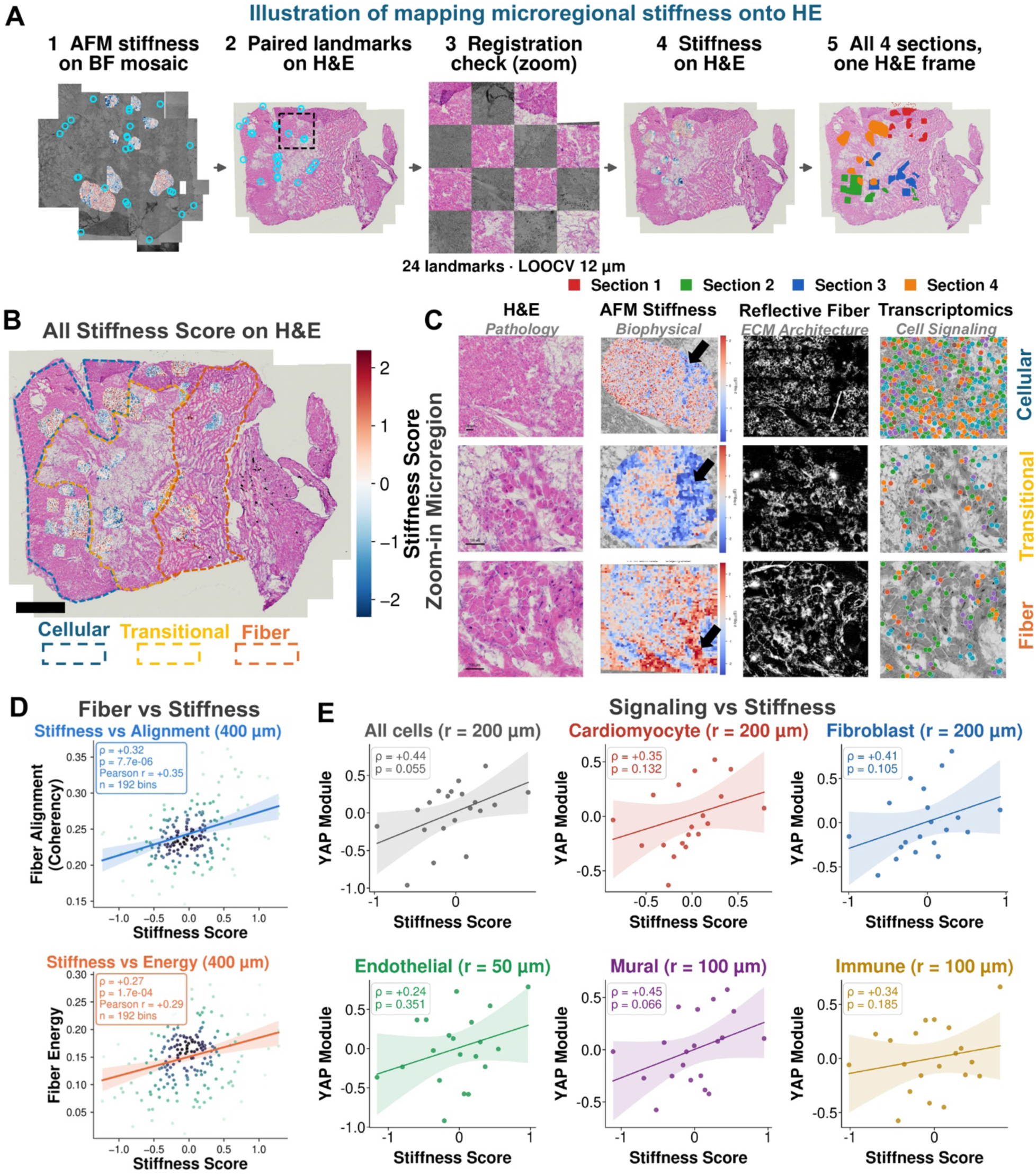
Micro-regional integration of stiffness and transcription. (A) Registration workflow for AFM maps from four serial sections: AFM bright-field images, corresponding H&E reference, landmark selection, post-registration QC, and registration onto a common H&E frame. (B) All stiffness scores (per-probe z-scored log₁₀E) mapped onto H&E with regional annotation. Scale bar, 2 mm. (C) Representative micro-regions from the Cellular, Transitional, and Fiber zones showing co-registered H&E, AFM stiffness, collagen reflectance, and spatially mapped cell types, arrows indicate fibers intertwined. (D) Stiffness versus fiber alignment (coherency) and fiber energy in 400 µm bins (n = 192 bins, each > 5 valid curves). (E) YAP module score versus local stiffness score for all cells and for each cell type (stiffness radius indicated, 20 stiffness-ordered pseudo-bins per panel).

To relate local stiffness to transcription, we assigned each cell an environmental stiffness score by averaging stiffness measurements within a cell-type-scaled radius (200 µm for fibroblasts and cardiomyocytes, 100 µm for mural and immune cells, and 50 µm for endothelial cells, reflecting their differing size and spatial spread). Because each analysis was performed within a single cell type, associations are not driven by differences in cell-type composition. Cells were aggregated into stiffness-ordered pseudo-bins (20 per cell type), and bin-mean transcriptional scores were correlated with bin-mean stiffness. The YAP module score increased with local stiffness in every cell type examined (ρ = 0.24–0.45) and in the pooled analysis (ρ = 0.44) (**Fig. 4E**). This directionally consistent trends across cell types are compatible with stiffness-associated YAP activation.

Beyond YAP, pathway-level analysis identified transcriptional programs shared across multiple cell types that scaled with local stiffness: FOXO-mediated transcription, KEAP1–NFE2L2 signaling, cellular response to chemical stress, and several senescence programs (oncogene-induced, PTEN stability and activity, and oxidative-stress-associated) were positively associated with increasing stiffness (**Supplementary Fig. 7**), consistent with stiffness-induced cellular stress and senescence programs (32). Notably, endothelial cells showed a strong negative correlation between stiffness and vasculature-development programs (**Supplementary Fig. 7**), consistent with the established suppression of angiogenesis by matrix stiffening (32).

Together, micro-regional integration resolves tissue mechanics at the cell–matrix interface and links local stiffness to transcriptional programs within individual cell types. By mapping stiffness around individual cells, the framework converts spatial correlation into specific, directional hypotheses of mechano-regulated signaling.

### Multiscale spatial mechanomics links matrix stiffness to an endothelial interferon program in human failing hearts

Given the central role of vascular dysfunction in heart failure, we quantified vascular features and observed decreasing vessel density, capillary density, and NG2⁺ pericyte coverage from the Cellular to the Fiber zone (**Fig. 5A**). We next related endothelial transcriptional profiles to macro- and micro-regional mechanics. EC-specific pseudotime analysis independently positioned the Transitional zone as an intermediate state between the Cellular and Fiber zones (**Fig. 5B**), supporting the use of the spatial gradient as a proxy for remodeling progression. Along this axis, canonical EC-identity genes (FLT1, BTNL9, VWF, KLF2) were expressed early, while an endothelial–mesenchymal transition (EndMT)-like signature (ZEB2, FN1, COL3A1, FBN1, BNC2) emerged late (**Fig. 5C**), consistent with progressive loss of endothelial identity and gain of mesenchymal identity during fibrotic maturation (33, 34).

**Figure 5.**
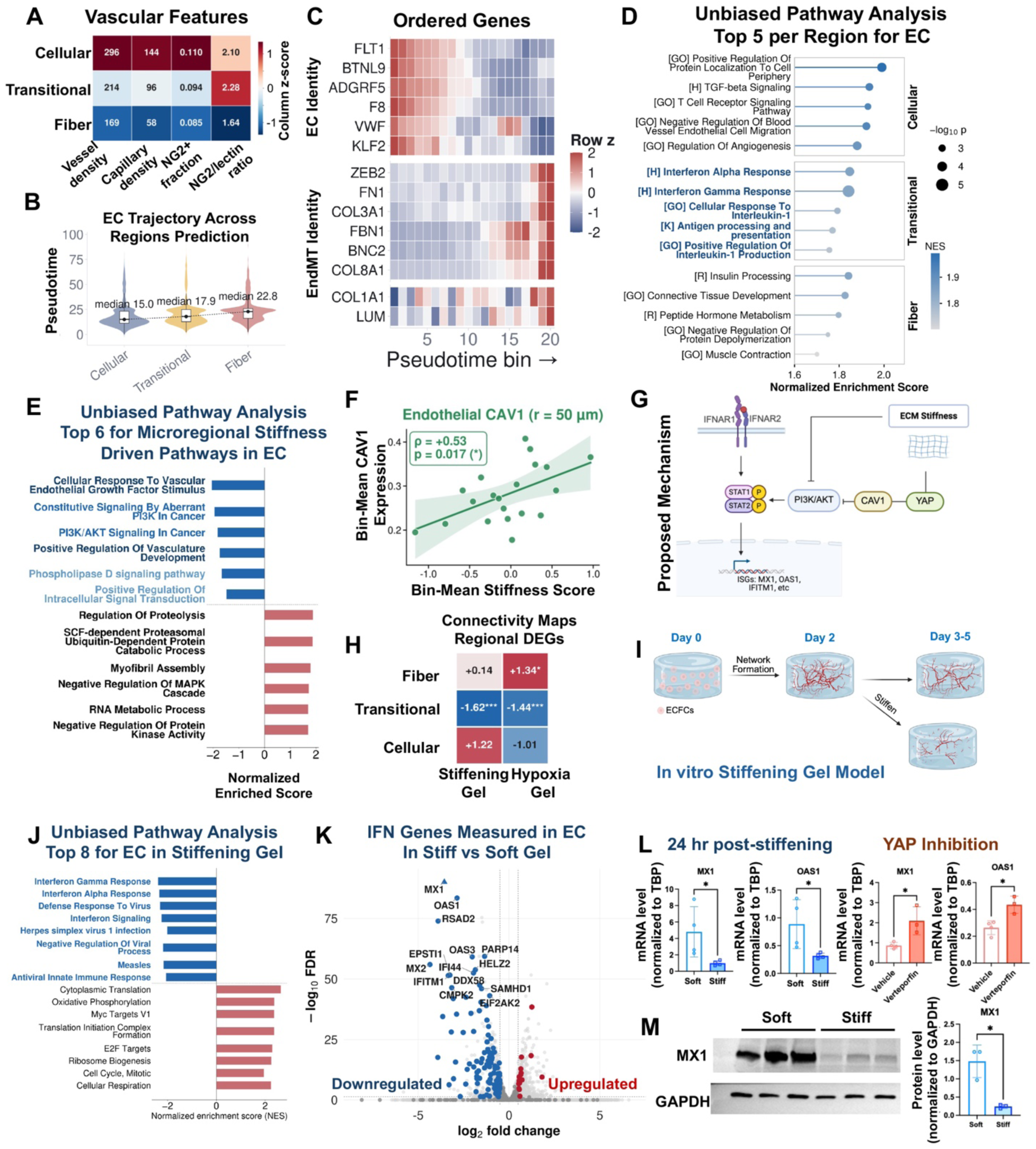
Multiscale spatial mechanomics links matrix stiffness to vascular dysfunction. (A) Regional vascular features: vessel density (/mm^2^), capillary density (/mm^2^), NG2⁺ fraction, and NG2/lectin area ratio, values are zone means, and color indicates column z-score. (B) EC pseudotime by region (medians indicated, rooted on cellular region ECs). (C) Expression of EC-identity and EndMT-associated genes across 20 pseudotime bins (row z-score). (D) Top five enriched pathways in ECs per region (dot size, −log₁₀ P; color, NES). (E) Top pathways correlated with local stiffness in ECs (50 µm radius). (F) Endothelial CAV1 expression versus local stiffness score (20 stiffness-ordered pseudo-bins; Spearman ρ, nominal P). (G) Proposed mechanism: stiff matrix activates YAP and CAV1, restraining PI3K/AKT-dependent STAT1/2 activation and ISG expression. (H) Connectivity scores between regional EC DEGs and bulk RNA-seq signatures of ECFCs in stiffening and hypoxic gels (*p < 0.05, ***p < 0.001). (I) In vitro stiffening-gel model. (J) Top pathways in ECFCs in stiff versus soft gels 24 h after stiffening. (K) Interferon-related genes in stiff versus soft gels. (L) qPCR of MX1 and OAS1 24 h after stiffening (soft vs stiff) and in stiff gels treated with vehicle or verteporfin (N = 3-4, T-test, *, p<0.05). (M) Western blot and quantification of MX1 in soft and stiff gels (N = 3, T-test, *, p<0.05).

Regional differential expression and pathway analysis reinforced this zonal organization of endothelial programs. Cellular-zone ECs were enriched for vascular programs, including regulation of angiogenesis, positive regulation of protein localization to the cell periphery, and TGF-β signaling. In contrast, Fiber-zone ECs showed structural and metabolic programs, such as connective-tissue development and insulin processing (**Fig. 5D**). Between these, the top five pathways in Transitional-zone ECs were all innate-immune and interferon responses: interferon-α response, interferon-γ response, cellular response to IL-1, antigen processing and presentation, and positive regulation of IL-1 production (**Fig. 5D**). The interferon-α and -γ Hallmark sets share many interferon-stimulated genes (ISGs), and we therefore refer to this as an endothelial interferon program. Together, these results define a spatial sequence of endothelial states across the remodeling front: vascular in the Cellular zone, interferon/innate-immune in the Transitional zone, and mesenchymal-like in the Fiber zone.

Parallel analysis of other populations showed the same broad zonal logic. Mural cells were enriched for vascular programs (transport across the blood–brain barrier, cellular response to VEGF) in the Cellular zone and for connective-tissue, cartilage, and bone-development programs in the Fiber zone (**Supplementary Fig. 8A, B**), consistent with the cartilage-like mesenchymal phenotype reported in mature scar (35). Immune cells in the Cellular zone upregulated vascular- and ECM-regulatory programs, including negative regulation of endothelial proliferation (**Supplementary Fig. 8C, D**). In the Transitional zone, immune cells were dominated by NF-κB signaling and lymphoid-interaction programs, including allograft rejection, immunoregulatory lymphoid interactions, and T-cell activation (**Supplementary Fig. 8D**). These observations highlight an inflammatory signature within the Transitional zone, in which the interferon program was most prominent in endothelial cells (**Supplementary Fig. 9A**).

Micro-regional integration further showed that mechanosensing and vascular programs track local stiffness. Unbiased pathway analysis of transcripts correlated with local stiffness around ECs identified vascular-development, VEGF-response, and PI3K/AKT signaling programs as the top programs decreasing with stiffness (**Fig. 5E)**. A previous study described an enhanced interferon response in caveolin-1 (CAV1)–deficient ECs through PI3K/AKT signaling (36). CAV1 is a transcriptional target of YAP, and endothelial CAV1 expression correlated positively with local stiffness (**Fig. 5F**). We therefore proposed that stiff matrix activates YAP and CAV1, restraining PI3K/AKT and downstream ISG expression, so that the soft Transitional matrix permits the endothelial interferon program (**Fig. 5G**). Consistent with an interferon response in the border zone, STING and MX1 showed increased colocalization with lectin in both the Transitional and Fiber zones compared with the Cellular zone (**Supplementary Fig. 9**). This suggests that additional, non-mechanical cues also contribute in vivo. Despite the heterogeneous tissue environment, MX1+/Letin+ ratio showed a negative trend with increased stiffness in additional human heart failure samples (**Supplementary Fig. 9**), supporting an inhibited EC-IFN signature.

To disentangle biophysical and biomechanical in vivo cues, we turned to our previously established two-step hydrogel platform that allows Endothelial colony-forming cells (ECFCs) to form lumenized networks in a soft matrix (37). Brief ruthenium/LED exposure then stiffens the gel on demand (38), enabling tuning mechanical properties to a desired stiffness to model mechanical changes observed in tissue. We first compared regional endothelial DEGs against bulk RNA-seq from ECFCs cultured in stiffening hydrogels (38). Transitional-zone DEGs were strongly anti-correlated with both the stiff and hypoxia gel signatures; Fiber-zone DEGs were positively correlated, and Cellular-zone DEGs correlated positively with stiff but negatively with hypoxia (**Fig. 5H**). This pattern is consistent with border-zone pathobiology and supports that the platform captures the biophysical cues of explanted human failing hearts.

To test whether ECM stiffness regulates the endothelial interferon program, we profiled ECFCs RNA expression on IFN target transcripts at 24 and 48 h post-stiffening (**Fig. 5I**). Bulk RNA-seq at 24 h showed enrichment of translation, oxidative-phosphorylation, and cell-cycle programs in stiffened gels. The most strongly down-regulated pathways across multiple databases were interferon-related (**Fig. 5J**), the same programs enriched in the transitional zone defined in human specimen. Of 603 interferon genes measured, 134 were significantly altered by stiffening, the great majority (119) down-regulated (**Fig. 5K**).

We next examine where stiffness influences the pathway. Because a STING–interferon signature has been reported in the ischemic border zone (39) and was observed in our tissue staining (**Supplementary Fig. 10**), we examined whether stiffness regulates interferon sensing or production. Neither IFNβ transcript levels nor STING–lectin colocalization differed detectably between soft and stiff gels (**Supplementary Fig. 10**), pointing to a stiffness effect in downstream of interferon production. Consistent with this, qPCR and western blot confirmed suppression of the canonical ISGs MX1 and OAS1 at 24 h (**Fig. 5L, M and Supplementary Fig. 10**). This suppression was transient: by 48 h, ISG levels no longer differed between soft and stiff gels (**Supplementary Fig. 10**), identifying stiffness-mediated ISG damping as an early mechano-response. Furthermore, YAP inhibition with verteporfin, applied immediately after stiffening, relieved the stiffness-dependent suppression of MX1 and OAS1 (**Fig. 5L**) and IFITM1 (**Supplementary Fig. 10**) in stiff gels. Verteporfin had no such effect in soft gels (**Supplementary Fig. 10**), indicating that its action is specific to the stiffness-activated state.

Taken together, the in situ mechanomics framework links endothelial states and vascular dysfunction to tissue mechanics at both macro- and micro-regional levels. Integration with a controlled in vitro stiffening model demonstrates that the endothelial interferon program is regulated by ECM stiffness, with pharmacological evidence consistent with YAP involvement. By joining directly measured mechanics to cell-resolved signaling and to a stiffness-controlled validation arm, the framework provides a generalizable route from spatial mechano-transcriptomic observation to testable mechanism.

## Discussion

Explanted human failing hearts provide valuable opportunities to investigate disease-associated mechanisms within a clinical context that is difficult to reproduce in controlled models. However, their spatial heterogeneity complicates mechanistic interpretation, motivating approaches that preserve and integrate local tissue context. Here, we established a multimodal mechanomics platform that integrates directly measured tissue mechanics with spatial transcriptomics, multiplexed imaging, and histology in fresh explanted human failing hearts. By connecting these modalities within a common spatial framework, the platform enables cross-scale interrogation of relationships among ECM organization, tissue mechanics, vascular structure, and cellular signaling directly in diseased human myocardium. The inclusion of a controllable stiffening hydrogel-based in vitro model also provides a route to test mechanistic hypotheses generated from patient specimen data.

Application of the platform to the ischemic cardiac border zone revealed that fibrotic remodeling is mechanically heterogeneous. A simple progression from soft, healthy tissue to stiff, mature scar cannot adequately describe the disease. Instead, the transitional region represents a distinct remodeling state in which ECM deposition, organization, and mechanical maturation are not fully coupled. Our multimodal measurements resolve this discordance at the protein and structural levels. Across four additional failing hearts, stiffness was not associated with collagen I abundance but tracked tissue features of mature remodeling, and at the microregional scale it tracked fiber alignment. This suggests that the discordance is stage-dependent. Matrix is produced most actively where it has not yet been organized and crosslinked, so deposition marks remodeling in progress while stiffness marks remodeling completed. This finding highlights the importance of measuring local material properties directly, rather than using ECM abundance or regional pathology alone as a proxy for tissue mechanics. More broadly, it suggests that spatially distinct remodeling niches may possess unique biological properties that are obscured by bulk measurements.

The spatial coupling of mechanics and molecular profiles further revealed that cell signaling is organized along the remodeling landscape. In particular, the endothelial interferon program was associated with the mechanically soft transitional region, whereas different vascular states predominated in the surrounding tissue. Controlled matrix stiffening in vitro supported a direct regulatory relationship between matrix mechanics and endothelial interferon responsiveness with verteporfin-sensitive effects consistent with YAP involvement. CAV1 and PI3K/AKT were nominated as potential downstream components, although their direct requirement remains to be established. Nevertheless, these mechano-responses differentiate EC-IFN from previously reported STING-IFN enrichment in the cardiac border zone (39), identifying a potential protective role for tissue mechanics in inflammation that has been previously overlooked.

Clinical interpretation of these findings requires distinguishing the chronic human interface examined here from experimentally defined acute border zones (40). We define the chronic peri-infarct border zone as a histologically identified scar–myocardium interface in end-stage ischemic cardiomyopathy. Identifying and investigating this interface in humans remains challenging because access to appropriately sampled tissue is limited, and available explants reflect accumulated pathological changes and clinical interventions (15). These histories complicate inference about infarct timing and remodeling sequence, while providing valuable resources for mechanistic studies. Previous spatial studies highlight diverse molecular niches in infarcted human myocardium (15, 24, 39), and our approach complements these studies by integrating directly measured local passive mechanics with tissue architecture and cell-state information across multiple scales. Within-specimen comparisons share patient-level history and reduce between-patient variability, although extending the analysis to additional specimens and more diverse patient populations would broaden the impact of the biological findings. Currently, the fully integrated spatial transcriptomic analysis is limited to one human myocardial specimen, selected for its clearly defined regional differences. Although additional hearts support selected mechanical–architectural associations, the human tissue observations remain exploratory rather than definitive.

Several technical limitations should be considered. AFM provides high-resolution mechanical measurements with a trade-off for spatial coverage. Moreover, apparent modulus values depend on experimental and modeling conditions, which requires rigorous quality control and standardization. Registration across tissue sections introduces spatial uncertainty, and spatial transcriptomics provides a molecular snapshot with inherent data sparsity. Thus, advances in individual techniques would strengthen the spatial resolution and interpretability of future mechanomics studies.

Despite these limitations, this study establishes spatial mechanomics as a strategy for directly linking local tissue mechanics with cell-state signaling in explanted human hearts with failure. By resolving mechanical heterogeneity in the fibrotic myocardium, the study offers a valuable multimodal resource for the cardiac research community and identifies mechanobiological associations that separate mechanical and molecular analyses may obscure. The discovery of a mechanically regulated endothelial interferon program, followed by controlled experimental testing, demonstrates that a well-designed multimodal human tissue analysis can generate biologically relevant and testable hypotheses without requiring a large cohort. With deeper insight into the spatiotemporal relationships between tissue mechanics and local cell signaling in heart failure, mechanotherapy design may become more feasible and effective.

## Methods

### Human Samples Acquisition and Process

Explanted heart tissue was obtained from patients undergoing heart transplantation. Hearts were cross-sectionally sliced one-third of the distance from the apex; left ventricular tissue was dissected, flash-frozen in liquid nitrogen, and stored at −80 °C as part of the Duke Human Heart Repository (IRB protocol Pro00005621) until analysis. Border zone regions were identified by gross inspection and H&E staining as tissue in which a transition from cardiomyocyte-rich myocardium to replacement fibrosis was present within a single section. Hearts showing only interstitial fibrosis without such a transition were analyzed as additional ischemic cardiomyopathy hearts. Patient demographics are provided in Supplementary Table 1. Tissue was transferred under IRB protocol Pro00118705 and cryosectioned for analysis. Tissues were sectioned at thicknesses of 20 or 25 µm for AFM, 25 µm for spatial transcriptomics, and 10 µm for staining-only analyses. The section order of Heart1 and corresponding processing was listed in Supplementary Table 3.

### Atomic Force Microscopy (Mechanical mapping)

Mechanical properties were mapped by AFM in two modes: indentation (contact-mode) and dynamic microrheology, providing elastic and viscoelastic characterization, respectively. Measurements were performed in submerged conditions on a NanoWizard V BioScience system (Bruker) equipped with SAA-SPH-1/5/10UM spherical probes at a setpoint force of 3/5/7.5 nN. For microrheology, probes were oscillated at 10 Hz with 20 nm amplitude for a minimum of five cycles. Storage modulus, loss modulus, and loss tangent were calculated by fitting force–displacement oscillation curves assuming a Poisson’s ratio of 0.5. For quasi-static indentation, contact model (Hertz/Sneddon) is used for curve fitting.

Force curves were processed in the Bruker AFM Data Analysis station. A subset of high-quality curves was used as a training reference to define fitting-quality criteria, after which poorly fitting and extreme-value curves were excluded. Specifically, curve quality was assessed using raw vertical cantilever deflection, with baseline non-return (BNR) defined as the mean signal in the last 10% of retraction minus the mean signal in the first 10% of approach, divided by the full approach signal range. A linear fit to the initial approach baseline was extrapolated to the retract endpoint to calculate residual normalized BNR. Thresholds were derived using scan-level clean and adhesion-contaminated subsets from two separate training sessions (5,199 curves in total). The adopted filter retained a curve if |BNR_norm| ≤ 0.2883 or |residual_BNR_norm| ≤ 0.6170, and excluded scans in which more than 85% of curves failed both criteria. To enable comparison across acquisitions, positive finite apparent moduli were log10-transformed and standardized within each probe/tip as (log10 E − mean_tip)/SD_tip.

### Multiplex IF and HE stains

Tissue sections or hydrogel-embedded cells were fixed in 3.7% paraformaldehyde (20 min, RT, or overnight at 4 °C), permeabilized with 0.1% Triton X-100, washed in PBS, and blocked in 1% BSA/PBS (1 h, RT). Primary antibodies (Supplementary Table 3) were applied overnight at 4 °C. Sections were washed 3× in PBS, incubated with secondary antibodies (Supplementary Table 2, need check details) and DAPI (1 h, RT), washed 3× in PBS (5 min each), and imaged. For iterative multiplexed staining, fluorophores were quenched after each round in H₂O₂-containing quenching solution under light exposure (45 min) (41). Sections were re-blocked in BSA and incubated with the next set of fluorophore-conjugated antibodies before re-imaging. For H&E, fixed sections were stained with an H&E kit, dehydrated through graded ethanol and xylene, and mounted.

### Imaging and image analysis

Sections were imaged on a Nikon AX-R confocal microscope with NIS-Elements software, using consistent settings within each experiment. Whole-section mosaics were acquired with the Large Image module using optimal-path tile acquisition and stitching. H&E and brightfield images were acquired by transmitted-light diascopic illumination. H&E images for regional analysis were acquired at 10× (0.436 µm/pixel); selected sections were imaged at 20× (≈0.218 µm/pixel) for cardiomyocyte morphometry.

Fluorescence intensity and colocalization were analyzed in NIS-Elements Analysis and Fiji/ImageJ (42) with identical preprocessing across regions within a section. Corresponding landmarks between each image and the H&E section were selected manually in BigWarp (43). Fluorescence and reflectance images were warped to the H&E frame in BigWarp (affine/thin-plate spline). The warped images were then further quantified per region using Python (scikit-image, SciPy) (44, 45).

H&E images were color-deconvolved (Ruifrok–Johnston method, scikit-image) (44, 46). The hematoxylin channel was Gaussian-smoothed (σ = 0.8) and Otsu-thresholded within tissue. Objects and holes < 8 µm^2^ were removed and touching nuclei were separated by distance-transform watershed. Nuclear density was calculated as nucleus centroids per mm^2^ of region. The eosinophilic mask was obtained by Ostu thresholding of HSV saturation within tissue. Clear space was defined as tissue outside the eosinophilic and nuclear masks.

Collagen fiber architecture was quantified using a structure-tensor analysis on the reflectance and COL1 for Heart 1 and 5, respectively. Coherency and fiber energy were averaged over fiber pixels. Fiber thickness was estimated from the skeletonized mask via Euclidean distance transform. Reflective intensity and collagen I-positive area were divided by the non-clear-space fraction of each region to account for differences in tissue packing. Structure-tensor results were cross-validated against ImageJ OrientationJ (47) outcome.

Lectin fluorescence served as the pan-endothelial signal. Vessels were segmented after median filter and white top-hat filtering. Connected objects ≥ 30 µm2 were counted as vessel profiles and assigned to the pathology region containing their centroid. Subtypes were classified by equivalent diameter (capillary <10 µm; small 10–25 µm; medium 25–75 µm; large >75 µm).

Cardiomyocyte cross-sectional area was approximated from 20× H&E by tile-local Otsu thresholding of HSV saturation and marker-controlled watershed separation. Transverse profiles with area 50–2,000 µm² and circularity ≥ 0.40 were retained. Values represent 2D cross-sectional area.

### Multimodal image registration

The H&E whole-section image served as the fixed anatomical reference. Landmarks (17–25 per session, prioritizing vessel bifurcations, tissue edges, and cavities) were selected on each moving image and the H&E in BigWarp (43) (Fiji/ImageJ). A six-degree-of-freedom affine transformation was compared against a nonlinear thin-plate-spline (TPS) transformation. TPS regularization was selected per AFM session by a smoothing sweep with leave-one-landmark-out cross-validation. Transformations were evaluated primarily by leave-one-out landmark error, along with local and whole-overlap mutual information, normalized cross-correlation, overlap fraction, and visual inspection of boundaries and checkerboard overlays. TPS improved leave-one-out landmark error over affine in all sessions (60.05, 73.28, 51.46, and 12.23 µm in the former vs 65.17, 89.55, 97.92, and 15.15 µm in the latter) and was adopted for final AFM-to-H&E placement for fine-resolution mechanical alignment. Deformation QC included transformed grid and Jacobian/determinant diagnostics, with no folded or extreme grid regions reported for the tested configurations. Detailed registration comparisons and QC are provided in the Supplementary Figure 6 & Table 4. For regional microrheology, the AFM bright-field mosaic was aligned to the H&E reference using an affine transformation fitted to 43 anatomical landmarks. Rectangular force-map locations were reconstructed from recorded stage geometry. Point-series acquisitions lacked recoverable absolute stage coordinates and were assigned approximate H&E locations from the sampling record. Their individual display coordinates were reconstructed within the assigned regions and were used for visualization rather than fine-scale localization.

All channels from a given mosaic were mapped to H&E using the validated transformation and resampled onto a 0.25-scale canvas (1.7455 µm/pixel). Pathology regions (Fiber, Transitional, Cellular) were annotated in QuPath, exported as GeoJSON, rasterized onto the common canvas, and used to assign registered pixels, image objects, AFM measurements, and transcriptomic nuclei by coordinate sampling.

### Spatial transcriptomics: tissue processing and sequencing

OCT-embedded cardiac tissue was cryosectioned at 25 µm onto a Trekker Spatial U tile (TrekkerU_CX platform; tile U0121_001). Spatial library preparation and nuclei recovery followed the manufacturer’s protocol. Single-nucleus RNA sequencing was performed at the Duke Molecular Genomics Core on an Illumina platform (10x GEM-X 3’ v4, NovaSeq X Plus, 10B flow cell). Reads were processed with Cell Ranger v10.0.0 to generate nucleus-by-gene matrices, and spatial barcodes were matched with the TREKKER pipeline v1.4.0, retaining only nuclei confidently assigned to a single spatial location. Across the two captures from the same tissue slide (Heart N1, N2), 55,350 nuclei were detected; TREKKER positioned 35,933, of which 25,124 had exactly one confident location (12,431 N1; 12,693 N2).

### QC and Annotation

TREKKER-positioned matrices were used for spatial analysis. Captures were merged with TREKKER Merger v1.4.0, retaining raw counts, SCTransform-normalized expression, coordinates, and embeddings. QC on the 25,124 positioned nuclei retained cells with 500–50,000 UMIs, >200 genes, <10% mitochondrial and <5% ribosomal RNA, removing 570 and retaining 24,554 (median 3,310 UMIs, 1,758 genes, 2.34% mitochondrial, 0.50% ribosomal). QC and Clustering were conducted using Seurat (48). Identities were assigned from canonical markers and cross-checked with scType (49) (RYR2/TNNT2, cardiomyocytes; DCN/COL1A1, fibroblasts; CDH5/PECAM1/VWF, endothelial; PROX1/LYVE1, lymphatic EC; KCNJ8/ABCC9, pericytes; MYH11/ACTA2, SMC; CD163/PTPRC, macrophages; ITK, T/NK; NRXN1, neuronal). 7,357 fibroblast nuclei were re-clustered (3,000 variable genes, 30 PCs, Louvain resolution 0.3) and 8 subtypes were identified by marker genes.

### Histology registration and regional annotation (transcriptomics)

Nuclear coordinates were registered to H&E with STalign (50), rasterized at 15 µm/pixel against the 0.25-scale H&E (1.75 µm/pixel; 8,496 × 6,503). Sixteen landmark correspondences initialized an affine transformation (including the reflection reconciling coordinate systems), followed by landmark-constrained LDDMM (2,000 iterations; diffeomorphism from iteration 100; σM 0.3, σB 0.15, σA 0.6, σP 5.0, a = 500, epV 100, nt 3). Mean landmark residual was 4.5 µm (max 10.9 µm; all below the 15 µm raster). A manual annotation on the registered H&E defined Fiber, Transitional, and Cellular regions. 24,151 of 24,554 nuclei fell within the tissue. Nucleus outside the mask will be assigned the nearest location using Euclidean distance.

### AFM–transcriptomic integration and stiffness-score analysis

AFM and nuclear coordinates were placed in the common H&E frame. Apparent moduli were log₁₀-transformed and standardized. Complementary pseudobulk analyses aggregated expression and stiffness score in 200 µm bins. Gene/module–stiffness associations were evaluated by Spearman or partial correlation. For visualization, nuclei or bins were ordered by stiffness into 20 equal-occupancy bins and bin-mean stiffness plotted against bin-mean expression. Bin-level results are treated as spatially aggregated exploratory associations, not independent biological replicates.

### Differential expression, enrichment, trajectory, and interaction analysis

Regional DE was performed within cell populations (one-region-vs-rest) using logistic regression in Seurat (48) on PrepSCTFindMarkers-processed SCT expression, with a 6-gene cardiomyocyte-contamination score, mitochondrial %, and ribosomal % as latent variables. DE required Bonferroni-adjusted P < 0.05 and |log₂FC| ≥ 0.25. GSEA used fgsea (genes ranked by sign(log₂FC) × −log₁₀P) against Hallmark (51), KEGG (52), Reactome (53), and GO-BP (54), reported at FDR < 0.25. Trajectory analysis was inferred with Slingshot (55) with Endothelial-specific analysis rooted at the Cellular-enriched cluster and Fibroblast-specific rooted from quiescent states. Spatial ligand–receptor signaling used NICHES (56) (50 and 100 µm neighborhoods; 30 µm sensitivity), with regional interactions requiring detection in ≥10% of vectors, mean NICHES Score ≥ 0.05, and |log₂FC| ≥ 0.25. Spatial autocorrelation of 152 ECM-panel genes was measured by Moran’s I on a six-nearest-neighbor, row-standardized graph. ECM module scores were computed with Seurat AddModuleScore on SCT data (50 control genes per expression bin).

### Cross-reference with bulk RNA-seq

Spatial endothelial programs were compared with bulk endothelial RNA-seq contrasts (hypoxia vs normoxia; stiff- vs soft-gel), significant at adjusted P < 0.05 and |log₂FC| > 0.5. A CMap-style connectivity analysis (57) tested the top 200 up- and 200 down-regulated bulk genes by fgsea against each spatial region ranking. The connectivity is computed using (NES_up − NES_down)/2, with positive values indicating resemblance to the perturbed condition.

### Cell Culture

All cells were cultured using standard, humidified cell cultureincubators at 37◦C and 5% CO2. Human umbilical cord blood-derived ECFCs were cultured in EGM2 (Lonza) prepared according to the manufacturer’s instructionswith an additional 10% HyClone FBS. For 2D expansion, cells were seeded on type I collagen (Corning)-coated tissue culture plates. For 3D hydrogel cultures, the media were further supplemented with 50 ng/mL of VEGF (PeproTech) and 25 ng/mL of bFGF (PeproTech) to support endothelial network formation.

### In vitro Stiffening Hydrogel and Drug Treatment

Hydrogels were prepared and stiffened as previously described [28]. Col-MA (8 mg/mL, Advanced Biomatrix) and HA-MA (20 mg/mL) stocks were prepared separately; Col-MA was neutralized (Advanced Biomatrix neutralization solution), then combined with HA-MA and PBS to a final 2.5 mg/mL Col-MA and 0.25 mg/mL HA-MA, and incubated at 37 °C for 30 min to form a physically crosslinked Col-HA gel. Photoinitiator (Ru 0.7 mg/mL, SPS 2.4 mg/mL final; Advanced Biomatrix) was applied for 10 min; secondary crosslinking was induced by 1 min white-LED exposure. For cell-laden gels, ECFCs were suspended (2 × 10⁶ cells/mL) in supplemented EGM-2, embedded, and cultured soft for 48 h to allow lumenized network formation. On Day 2, photoinitiator was added to all conditions and stiffening induced in stiff groups by 1 min LED exposure while soft controls were unstiffened; constructs were maintained 48 h before endpoint analysis. Verteporfin was added immediately after stiffening to 0.5 µg/mL final (vehicle: equivalent DMSO). Gels were fixed or flash-frozen at 24 or 48 h post-stiffening.

### RNA isolation and qPCR

Frozen samples were homogenized in TRIzol (Invitrogen). RNA was purified with the RNA Clean & Concentrator-5 kit (Zymo). cDNA was synthesized with GoScript RT Mix (Promega). qPCR used Maxima SYBR Green/Fluorescein Master Mix (ThermoFisher), with primers in Supplementary Table 6 and TBP as reference.

### Statistics

For in vitro assays, biological and technical replicates are denoted by N and n, respectively, in the figure legends. Comparisons were performed using two-tailed unpaired Student’s t-tests or ANOVA with multiple-comparison adjustment. Significance thresholds were ns, P > 0.05; *P ≤ 0.05; **P ≤ 0.01; ***P ≤ 0.001; and ****P ≤ 0.0001. Regional AFM measurements were compared using one-way ANOVA on log₁₀-transformed moduli and loss tangent, followed by Tukey HSD tests, or Welch’s ANOVA on untransformed adhesion, dissipation, and hysteresis area, followed by Games–Howell tests. P values were adjusted for the three pairwise comparisons within each mechanical metric. Regional imaging measurements were summarized descriptively. Associations between local stiffness and transcriptional programs were assessed using Spearman or partial correlations on 20-bin pseudobulk aggregates, with adjustment variables specified where applicable. Associations between stiffness and image features used Spearman correlation on spatial bins. Bins of 800 µm (heart 2-4) and 400 µm (heart 5) required more than 25 valid AFM curves. For the three-heart analysis, correlations were computed within each heart and averaged with equal weight per heart. P values were adjusted by BH across multiple features.

## Acknowledgement

We thank Takara Bio for providing the Trekker Spatial U tiles for spatial transcriptomics, especially Jason Whitham and Sam Stingley for their assistance. We want to thank Duke Molecular Genomics Core (MGC) for performing the following single-nucleus 10x library preparation and sequencing. We also thank Wei Yi and Jianjun Yao at Bruker for AFM technical support, and the Duke Pathology Core for histology staining.

## Declaration of interests and ethics

The authors declare no ethical or competing interests.

## Author contributions

YH and SG conceptualized and designed the studies. YH, CO, CA developed and performed experimental work and data analysis. RG, GE, AAL, and DEB enrolled patients and collected clinical samples. YH and SG wrote the manuscript. All authors contributed to the original draft or reviewed and edited the manuscript and approved the final form.

## Data availability

The data supporting the findings of this study, excluding restricted human sequencing data, will be deposited in the Duke Research Data Repository and made publicly available upon publication. Human sequencing data are not publicly available owing to participant consent restrictions. Requests for access may be directed to the corresponding author, with any release subject to approval of a study protocol amendment by the Duke University Institutional Review Board.

## Code availability

Custom code used for the analyses will be made publicly available upon publication through Zenodo and GitHub (https://github.com/huangyaqing-123/Cardiac_Mechanomics). The Zenodo archive is available to editors and reviewers through the private access link provided with the submission.

## Disclosure of AI use

Large language models (LLMs) were used to assist with language editing and refinement, reviewing the text and codes (debugging and organizing), visualization, and suggestions for manuscript structure and formatting. AI tools were not used to generate primary experimental data. All AI use was conducted under human supervision.

## References

1. A. Hallou, R. He, B. D. Simons, B. Dumitrascu, A computational pipeline for spatial mechano-transcriptomics. Nat Methods 22, 737–750 (2025).

2. J. M. Phillip, I. Aifuwa, J. Walston, D. Wirtz, The Mechanobiology of Aging. Annu Rev Biomed Eng 17, 113–141 (2015).

3. H. Liu et al., Dynamic and static biomechanical traits of cardiac fibrosis. Front Bioeng Biotechnol 10, 1042030 (2022).

4. R. G. Wells, Tissue mechanics and fibrosis. Biochim Biophys Acta 1832, 884–890 (2013).

5. Z. Mai, Y. Lin, P. Lin, X. Zhao, L. Cui, Modulating extracellular matrix stiffness: a strategic approach to boost cancer immunotherapy. Cell Death Dis 15, 307 (2024).

6. S. Majkut et al., Heart-specific stiffening in early embryos parallels matrix and myosin expression to optimize beating. Curr Biol 23, 2434–2439 (2013).

7. F. Triposkiadis, A. Xanthopoulos, J. Butler, Cardiovascular Aging and Heart Failure: JACC Review Topic of the Week. J Am Coll Cardiol 74, 804–813 (2019).

8. M. Writing Group et al., Heart Disease and Stroke Statistics-2016 Update: A Report From the American Heart Association. Circulation 133, e38–360 (2016).

9. N. G. Frangogiannis, Cardiac fibrosis. Cardiovasc Res 117, 1450–1488 (2021).

10. S. Hinderer, K. Schenke-Layland, Cardiac fibrosis - A short review of causes and therapeutic strategies. Adv Drug Deliv Rev 146, 77–82 (2019).

11. M. F. Berry et al., Mesenchymal stem cell injection after myocardial infarction improves myocardial compliance. Am J Physiol Heart Circ Physiol 290, H2196–2203 (2006).

12. S. Cho et al., Selective inhibition of stromal mechanosensing suppresses cardiac fibrosis. Nature 642, 766–775 (2025).

13. R. Emig et al., Passive myocardial mechanical properties: meaning, measurement, models. Biophys Rev 13, 587–610 (2021).

14. C. M. Nelson et al., Mechanobiology: Shaping the future of cellular form and function. Cell 187, 2652–2656 (2024).

15. D. M. Calcagno et al., Single-cell and spatial transcriptomics of the infarcted heart define the dynamic onset of the border zone in response to mechanical destabilization. Nat Cardiovasc Res 1, 1039–1055 (2022).

16. D. P. O’Regan et al., Cardiac MRI of myocardial salvage at the peri-infarct border zones after primary coronary intervention. Am J Physiol Heart Circ Physiol 297, H340–346 (2009).

17. K. Szummer et al., Improved outcomes in patients with ST-elevation myocardial infarction during the last 20 years are related to implementation of evidence-based treatments: experiences from the SWEDEHEART registry 1995-2014. Eur Heart J 38, 3056–3065 (2017).

18. M. Li, N. Xi, Y. C. Wang, L. Q. Liu, Atomic force microscopy for revealing micro/nanoscale mechanics in tumor metastasis: from single cells to microenvironmental cues. Acta Pharmacol Sin 42, 323–339 (2021).

19. N. Mathavan et al., Spatial transcriptomics in bone mechanomics: Exploring the mechanoregulation of fracture healing in the era of spatial omics. Sci Adv 11, eadp8496 (2025).

20. A. Dziewierz, B. Zdzierak, W. Wanha, G. Luca, T. Rakowski, The Irreversible March of Time: Ischemic Delay and Impact on Outcomes in ST-Segment Elevation Myocardial Infarction. J Cardiovasc Dev Dis 12 (2025).

21. K. Kobayashi et al., Dynamics of angiogenesis in ischemic areas of the infarcted heart. Sci Rep 7, 7156 (2017).

22. Z. Liu et al., Viscoelasticity of ECM and cells-origin, measurement and correlation. Mechanobiol Med 2, 100082 (2024).

23. Z. I. Kalcioglu et al., Tunable mechanical behavior of synthetic organogels as biofidelic tissue simulants. J Biomech 46, 1583–1591 (2013).

24. C. Kuppe et al., Spatial multi-omic map of human myocardial infarction. Nature 608, 766–777 (2022).

25. S. E. Lee et al., Spatial transcriptional landscape of human heart failure. Eur Heart J 46, 3098–3114 (2025).

26. K. Kanemaru et al., Spatially resolved multiomics of human cardiac niches. Nature 619, 801–810 (2023).

27. P. Snider et al., Origin of cardiac fibroblasts and the role of periostin. Circ Res 105, 934–947 (2009).

28. L. He, N. G. Frangogiannis, Revisiting the role of periostin in cardiac repair. Am J Physiol Heart Circ Physiol 330, H1208–H1210 (2026).

29. R. Patrick et al., Integration mapping of cardiac fibroblast single-cell transcriptomes elucidates cellular principles of fibrosis in diverse pathologies. Sci Adv 10, eadk8501 (2024).

30. I. Chimenti et al., The Role of Cardiac Fibroblast Heterogeneity in Myocardial Fibrosis and Its Novel Therapeutic Potential. Int J Mol Sci 26 (2025).

31. L. Mei et al., Fibroblast growth factor 7 alleviates myocardial infarction by improving oxidative stress via PI3Kalpha/AKT-mediated regulation of Nrf2 and HXK2. Redox Biol 56, 102468 (2022).

32. J. Song et al., Matrix Stiffness Induces Endothelial Network Senescence. Adv Sci (Weinh) 10.1002/advs.76304, e76304 (2026).

33. E. Romano, I. Rosa, B. S. Fioretto, M. Manetti, The contribution of endothelial cells to tissue fibrosis. Curr Opin Rheumatol 36, 52–60 (2024).

34. X. Sun, B. Nkennor, O. Mastikhina, K. Soon, S. S. Nunes, Endothelium-mediated contributions to fibrosis. Semin Cell Dev Biol 101, 78–86 (2020).

35. Z. Zhang, H. Zhu, Matrifibrocytes Redefine Cardiac Fibrosis: From Terminal Differentiation to Translational Modulation. J Cell Mol Med 30, e71174 (2026).

36. S. Gairhe et al., Type I interferon activation and endothelial dysfunction in caveolin-1 insufficiency-associated pulmonary arterial hypertension. Proc Natl Acad Sci U S A 118 (2021).

37. R. Schnellmann et al., Stiffening Matrix Induces Age-Mediated Microvascular Phenotype Through Increased Cell Contractility and Destabilization of Adherens Junctions. Adv Sci (Weinh) 9, e2201483 (2022).

38. K. T. C. D. Amelung, S. Ripsky, E. C. Warren, C. E. Oroke, S. Gerecht, Dynamic Matrix Stiffening Reprograms Endothelial Angiogenic Remodeling via α2-Integrin Mechanotransduction. Advanced Functional Materials 36, e75408. (2026).

39. V. K. Ninh et al., Spatially clustered type I interferon responses at injury borderzones. Nature 633, 174–181 (2024).

40. D. J. Hearse, D. M. Yellon, The “border zone” in evolving myocardial infarction: controversy or confusion? Am J Cardiol 47, 1321–1334 (1981).

41. J. R. Lin et al., Highly multiplexed immunofluorescence imaging of human tissues and tumors using t-CyCIF and conventional optical microscopes. Elife 7 (2018).

42. J. Schindelin et al., Fiji: an open-source platform for biological-image analysis. Nat Methods 9, 676–682 (2012).

43. P. H. J. A. Bogovic, A. Wong and S. Saalfeld, Robust registration of calcium images by learned contrast synthesis. 2016 IEEE 13th International Symposium on Biomedical Imaging (ISBI) 10.1109/ISBI.2016.7493463., 1123–1126 (2016).

44. S. van der Walt et al., scikit-image: image processing in Python. PeerJ 2, e453 (2014).

45. P. Virtanen et al., SciPy 1.0: fundamental algorithms for scientific computing in Python. Nat Methods 17, 261–272 (2020).

46. A. C. Ruifrok, D. A. Johnston, Quantification of histochemical staining by color deconvolution. Anal Quant Cytol Histol 23, 291–299 (2001).

47. R. Rezakhaniha et al., Experimental investigation of collagen waviness and orientation in the arterial adventitia using confocal laser scanning microscopy. Biomech Model Mechanobiol 11, 461–473 (2012).

48. Y. Hao et al., Dictionary learning for integrative, multimodal and scalable single-cell analysis. Nat Biotechnol 42, 293–304 (2024).

49. A. Ianevski, A. K. Giri, T. Aittokallio, Fully-automated and ultra-fast cell-type identification using specific marker combinations from single-cell transcriptomic data. Nat Commun 13, 1246 (2022).

50. K. Clifton et al., STalign: Alignment of spatial transcriptomics data using diffeomorphic metric mapping. Nat Commun 14, 8123 (2023).

51. A. Liberzon et al., The Molecular Signatures Database (MSigDB) hallmark gene set collection. Cell Syst 1, 417–425 (2015).

52. M. Kanehisa, M. Furumichi, Y. Sato, Y. Matsuura, M. Ishiguro-Watanabe, KEGG: biological systems database as a model of the real world. Nucleic Acids Res 53, D672–D677 (2025).

53. M. Gillespie et al., The reactome pathway knowledgebase 2022. Nucleic Acids Res 50, D687–D692 (2022).

54. C. Gene Ontology et al., The Gene Ontology knowledgebase in 2023. Genetics 224 (2023).

55. K. Street et al., Slingshot: cell lineage and pseudotime inference for single-cell transcriptomics. BMC Genomics 19, 477 (2018).

56. M. S. B. Raredon et al., Comprehensive visualization of cell-cell interactions in single-cell and spatial transcriptomics with NICHES. Bioinformatics 39 (2023).

57. J. Lamb et al., The Connectivity Map: using gene-expression signatures to connect small molecules, genes, and disease. Science 313, 1929–1935 (2006).

