## Supplementary Tables for "A multimodal spatial “mechanomics” reveals ECM and vascular heterogeneity in explanted human failing hearts"

### Supplementary Table 1. Clinical characteristics of human heart specimens

| **Characteristic** | **Heart 1** | **Heart 2** | **Heart 3** | **Heart 4** | **Heart 5** |
| --- | --- | --- | --- | --- | --- |
| Role in study | Border zone (Figs. 1–5) | Additional ICM heart (Fig. 2D, E) | Additional ICM heart (Fig. 2D, E) | Additional ICM heart (Fig. 2D, E) | Additional border zone (Fig. 2F) |
| Analyses | AFM; H&E; multiplexed IF; collagen reflectance; single-nucleus spatial transcriptomics | AFM; H&E; IF; collagen reflectance | AFM; H&E; IF; collagen reflectance | AFM; H&E; IF; collagen reflectance | AFM; H&E; IF |
| Sample type | Explant | Explant | Explant | Explant | Explant |
| Etiology | ICM | ICM | ICM | ICM | ICM |
| Sex | M | M | M | M | F |
| Age (y) | 69 | 67 | 64 | 61 | 58 |
| Race | White | Asian | White | White | White |
| LVEF (%) | 45 | 15–20 | 21 | 13 | 20 |
| HF classification | HFrEF (clinical history) | HFrEF | HFrEF | HFrEF | HFrEF |
| LV dilation | No | No | No | Yes | Yes |

### Supplementary Table 1. Continued: Clinical history and echocardiography

#### Heart 1

| **Clinical domain** | **Reported information** |
| --- | --- |
| Comorbidities | Angina, HTN, T2DM, OSA |
| Revascularization / devices | 4-vessel CABG (2001: LIMA–LAD; SVG–RCA, D1, OM1) with subsequent PCIs; thrombotic occlusion of SVG |
| Echocardiography | Mild LV systolic dysfunction with mild LVH; grade 1 diastolic dysfunction with normal LA pressure; normal RV systolic function; mild MR, trivial PR/TR, no AR; no valvular stenosis |

#### Heart 2

| **Clinical domain** | **Reported information** |
| --- | --- |
| Comorbidities | Pulmonary HTN, paroxysmal AF (s/p ablation), SVT/VT, CKD, HTN, mixed HLD |
| Revascularization / devices | 3-vessel CABG and PCI; STEMI s/p DES to proximal LAD; single-lead ICD |
| Echocardiography | Mildly enlarged LV with severe systolic dysfunction and grade 1 diastolic dysfunction; normal RV size and function; moderate MR/PR; aortic valve sclerosis |

#### Heart 3

| **Clinical domain** | **Reported information** |
| --- | --- |
| Comorbidities | Moderate MR, VT, HTN, prior NSTEMI; NYHA class I |
| Revascularization / devices | PCI (proximal Cx and LCx) |
| Echocardiography | Moderately enlarged LV with severe dysfunction and mild LVH; mildly enlarged RV with normal systolic function; moderate MR, trivial PR/TR; no valvular stenosis |

#### Heart 4

| **Clinical domain** | **Reported information** |
| --- | --- |
| Comorbidities | Bicuspid aortic valve with severe AS, HTN, HLD, paroxysmal AF (s/p PVI) |
| Revascularization / devices | Multiple PCIs; CRT-D |
| Echocardiography | Severely enlarged LV with mild concentric LVH and severe dysfunction; normal RV size and systolic function; mild MR/PR/TR |

#### Heart 5

| **Clinical domain** | **Reported information** |
| --- | --- |
| Comorbidities | Severe MR, T1DM, hypothyroidism |
| Revascularization / devices | STEMI s/p DES to LAD (5 y before transplant); MitraClip (2 y before transplant) |
| Echocardiography | Moderately enlarged LV with severe systolic dysfunction and no LVH (3D EF 26%); grade 1 diastolic dysfunction with normal LA pressure; normal RV systolic function; mild MR/TR, trivial AR/PR |

### Supplementary Table 2. Cryosectioning order for Heart 1

| **Section order** | **Thickness (µm)** | **Processing** | **Section separation from H&E reference (µm)** | **Registration metric (µm)** |
| --- | --- | --- | --- | --- |
| **1** | 25 | Regional microrheology; post-AFM IF staining of MX1/lectin/STING | 100 | 157.6 (Affine) |
| **2** | 25 | AFM indentation (Session 1); collagen reflectance imaging | 75 | 60.05 (TPS) |
| **3** | 25 | AFM indentation (Session 3) | 50 | 51.46 (TPS) |
| **4** | 25 | Spatial transcriptomics | 25 | 4.5 (STalign) |
| **5** | 25 | AFM indentation (Session 4); H&E staining | 0 (same section) | 12.23 (TPS) |
| **6** | 25 | AFM indentation (Session 2); post-AFM multiplexed IF staining | 25 | 73.28 (TPS) |

### Supplementary Table 3. Antibodies and staining reagents

| **Class** | **Reagent** | **Supplier** | **Catalog number** | **Application** | **Dilution** |
| --- | --- | --- | --- | --- | --- |
| Primary antibodies | Collagen I, Alexa Fluor 488 | Proteintech | CL488-67288 | Tissue IF | 1:100 |
| Primary antibodies | Collagen III | Abcam | ab6310 | Tissue IF | 1:100 |
| Primary antibodies | CD31, PE, clone WM59 | BD Biosciences | 555446 | Tissue IF | 1:50 |
| Primary antibodies | NG2, Alexa Fluor 488 | MilliporeSigma | AB5320A4 | Tissue IF | 1:50 |
| Lectin | UEA I lectin, DyLight 649 | Vector Laboratories | DL-1068-1 | Tissue and hydrogel IF | 1:50 |
| Primary antibodies | Vimentin | Santa Cruz Biotechnology | sc-373717 | Tissue IF | 1:100 |
| Primary antibodies | LOX | Invitrogen | PA1-16953 | Tissue IF | 1:200 |
| Primary antibodies | STING | Abcam | ab181125 | Tissue and hydrogel IF | 1:100 |
| Primary antibodies | MX1 | Abcam | ab95926 | Tissue IF; western blot | IF 1:300; WB 1:500 |
| Secondary antibodies and nuclear stain | Donkey anti-rabbit IgG, Alexa Fluor 488 | Invitrogen | A21206 | IF | 1:250 |
| Secondary antibodies and nuclear stain | Goat anti-rabbit IgG, Alexa Fluor 546 | Invitrogen | A11035 | IF | 1:250 |
| Secondary antibodies and nuclear stain | Goat anti-rabbit IgG, Alexa Fluor 633 | Invitrogen | A21071 | IF | 1:250 |
| Secondary antibodies and nuclear stain | Goat anti-mouse IgG, Alexa Fluor 488 | Invitrogen | A11029 | IF | 1:250 |
| Secondary antibodies and nuclear stain | Goat anti-chicken IgY, Alexa Fluor 488 | Invitrogen | A11039 | IF | 1:250 |
| Nuclear stain | DAPI | Invitrogen | D1306 | Nuclear counterstain | 1:1000 |
| Western blot | GAPDH-HRP conjugated | Cell Signaling Technology | 3683S | Western blot | 1:5000 |
| Western blot | Anti-rabbit IgG, HRP-linked | Cell Signaling Technology | 7074S | Western blot | 1:5000 |

### Supplementary Table 4. Session-level AFM registration performance

| **AFM session** | **Landmarks used** | **TPS smoothing parameter** | **Affine LOOCV error (µm)** | **TPS LOOCV error (µm)** |
| --- | --- | --- | --- | --- |
| Session 1 | 25 | 10⁶ | 65.17 | 60.05 |
| Session 2 | 17 | 10⁵ | 89.55 | 73.28 |
| Session 3 | 25 | 10⁶ | 97.92 | 51.46 |
| Session 4 | 24 | 10⁵ | 15.15 | 12.23 |

### Supplementary Table 5. AFM dataset assembly and analysis denominators

| **Session** | **Assembled AFM records** | **Records passing AFM QC** | **QC-passing records within H&E image bounds** |
| --- | --- | --- | --- |
| Session 1 | 27,754 | 23,362 | 20,952 |
| Session 2 | 34,719 | 30,055 | 30,055 |
| Session 3 | 29,517 | 28,034 | 28,034 |
| Session 4 | 40,885 | 38,114 | 38,114 |
| Total | 132,875 | 119,565 | 117,155 |

### Supplementary Table 6. Human qPCR primers

| **Gene** | **Forward primer 5′ to 3′** | **Reverse primer 5′ to 3′** |
| --- | --- | --- |
| MX1 | GGCTGTTTACCAGACTCCGACA | CACAAAGCCTGGCAGCTCTCTA |
| OAS1 | AGGAAAGGTGCTTCCGAGGTAG | GGACTGAGGAAGACAACCAGGT |
| IFITM1 | GGCTTCATAGCATTCGCCTACTC | AGATGTTCAGGCACTTGGCGGT |
| IFNB1 | CTTGGATTCCTACAAAGAAGCAGC | TCCTCCTTCTGGAACTGCTGCA |
| IFNA1 | AGAAGGCTCCAGCCATCTCTGT | TGCTGGTAGAGTTCGGTGCAGA |
| TBP | GCCAAGAGTGAAGAACAG | GAAGTCCAAGAACTTAGCTG |
