## Supplementary Video for "A multimodal spatial “mechanomics” reveals ECM and vascular heterogeneity in explanted human failing hearts"

### Slide 1
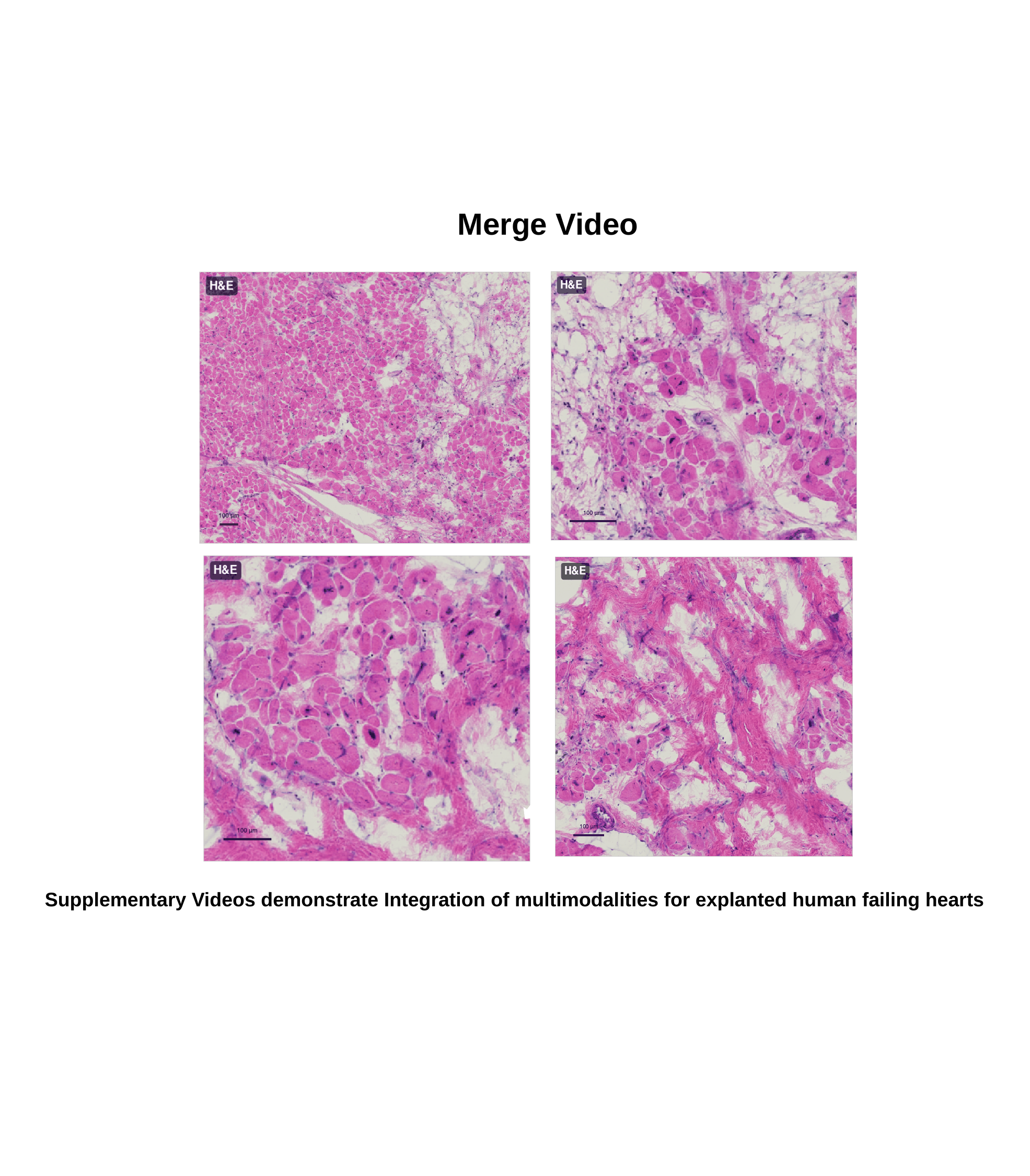

Merge Video
Supplementary Videos demonstrate Integration of multimodalities for explanted human failing hearts
