## Supplementary Figures for "A multimodal spatial “mechanomics” reveals ECM and vascular heterogeneity in explanted human failing hearts"

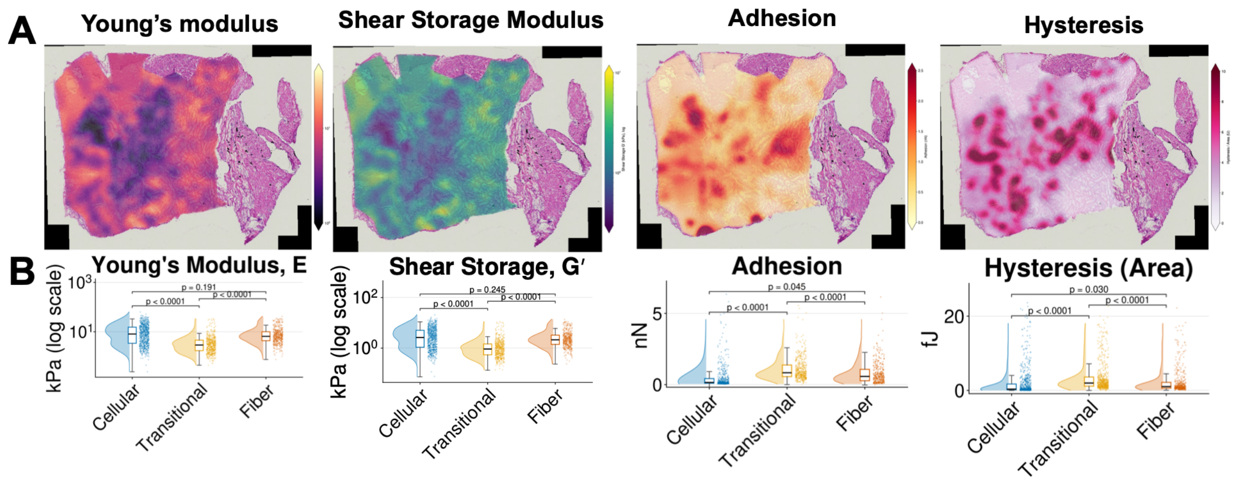


**Supplementary Figure 1. Additional mechanical properties across cardiac remodeling regions. (A)** Spatial maps of AFM-derived mechanical properties. **(B)** Distributions of the corresponding measurements across Cellular, Transitional, and Fiber regions.

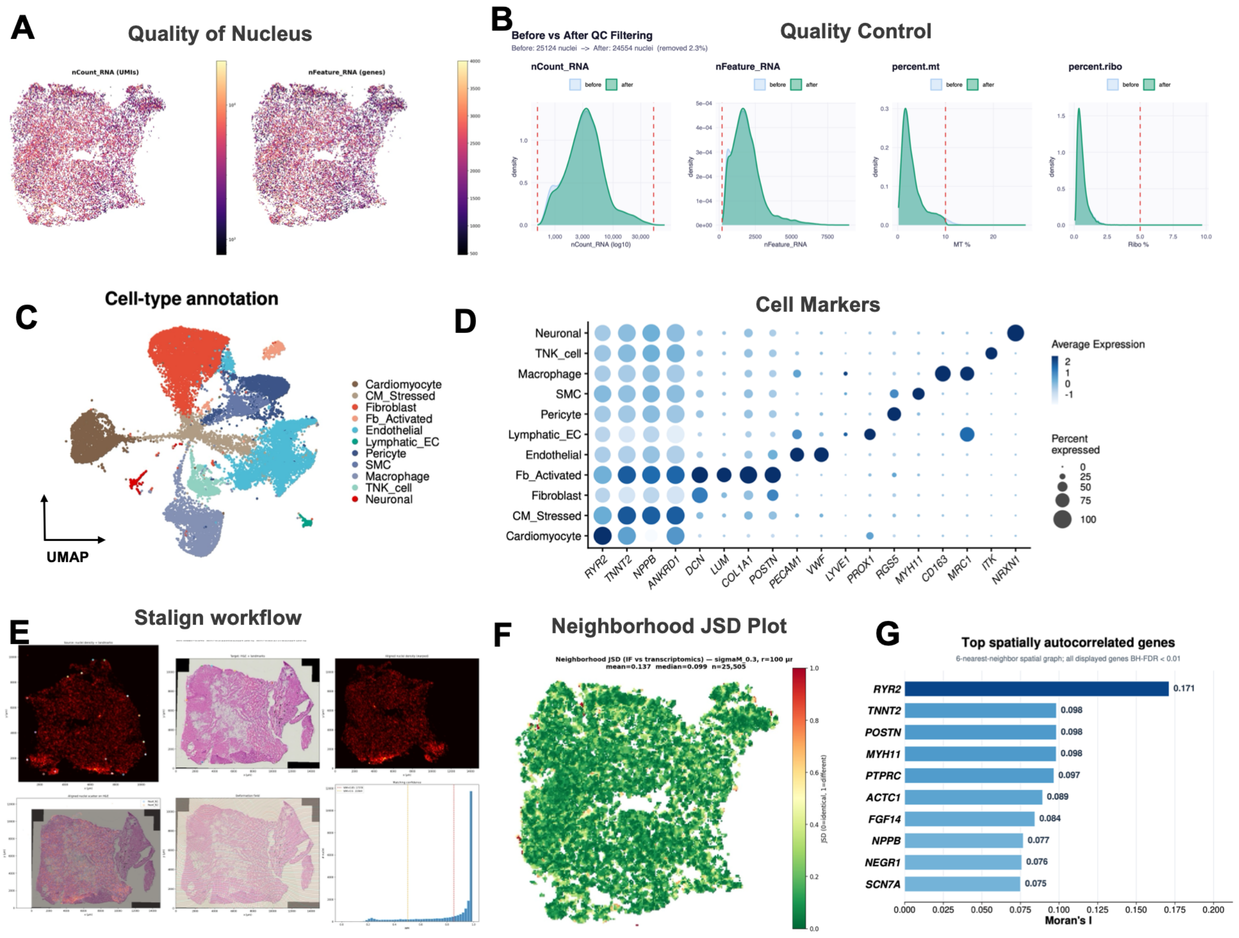

**Supplementary Figure 2. Spatial transcriptomic quality control, cell annotation, and registration to histology.** **(A)** Per-nucleus quality metrics, including UMI counts (nCount) and detected-gene counts (nFeature). **(B)** Quality-control workflow. **(C)** Uniform manifold approximation and projection (UMAP) of annotated cell populations. **(D)** Expression of selected cell-type markers. **(E)** Registration of spatial transcriptomic coordinates to the hematoxylin and eosin (H&E) reference using STalign. **(F)** Cross-modal comparison using Jensen–Shannon divergence (JSD). **(G)** Genes exhibiting spatial autocorrelation.

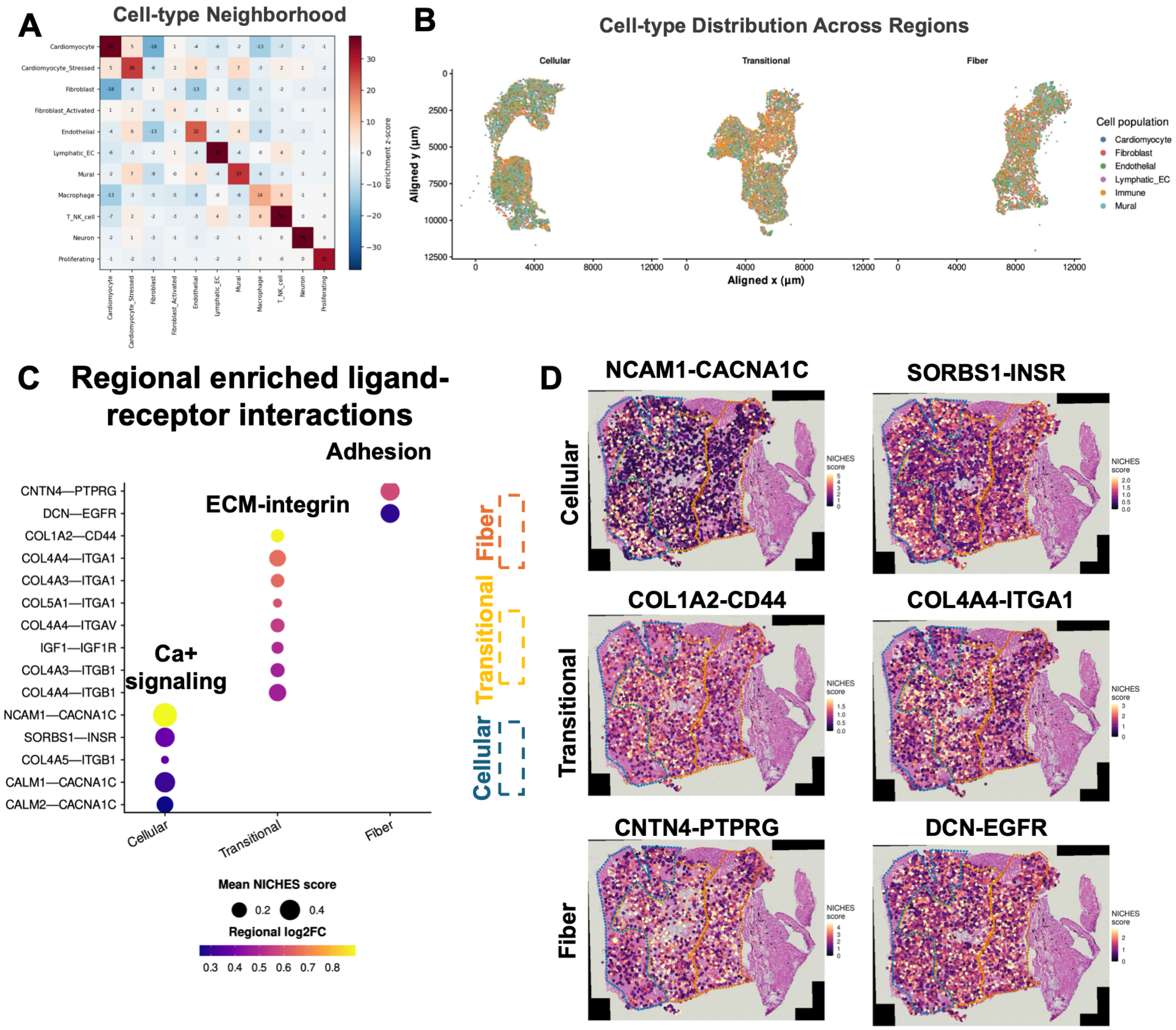


**Supplementary Figure 3. Spatial neighborhoods and inferred intercellular signaling across cardiac remodeling regions.** **(A)** Cell-type neighborhood enrichment calculated within a 50 µm radius using 1,000 permutations. **(B)** Cell-type distributions across Cellular, Transitional, and Fiber regions. **(C)** Regionally enriched ligand–receptor interactions. **(D)** Spatial maps of selected ligand–receptor interaction scores overlaid on H&E.

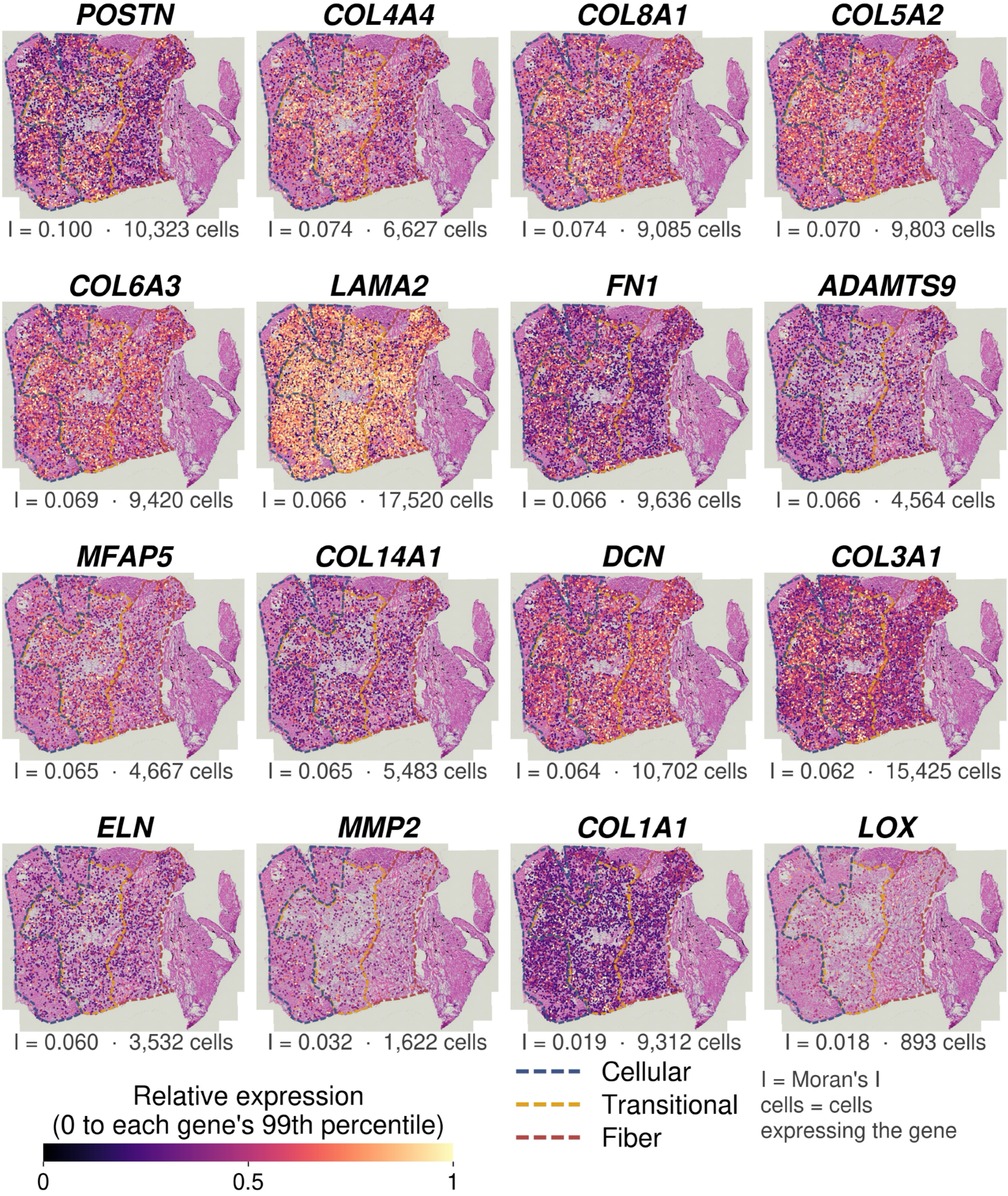


**Supplementary Figure 4. ECM transcriptional scores and spatial gene-expression patterns.** Spatial expression maps of selected ECM genes overlaid on H&E.

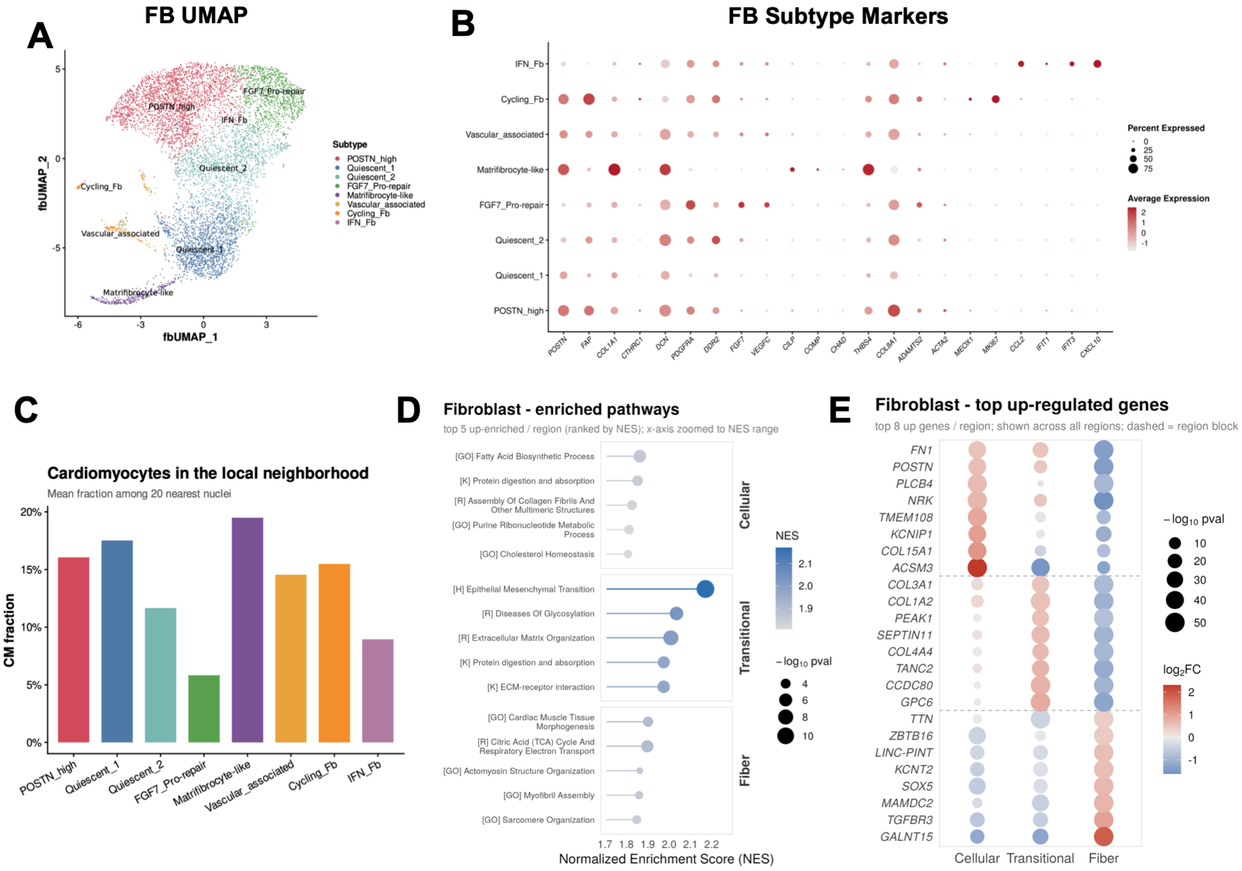


**Supplementary Figure 5. Fibroblast states and regional transcriptional programs.** **(A)** UMAP of fibroblast subpopulations. **(B)** Expression of selected marker genes. **(C)** Cardiomyocytes within local fibroblast neighborhoods. **(D)** Regionally enriched pathways in fibroblasts. **(E)** Regionally enriched fibroblast genes.

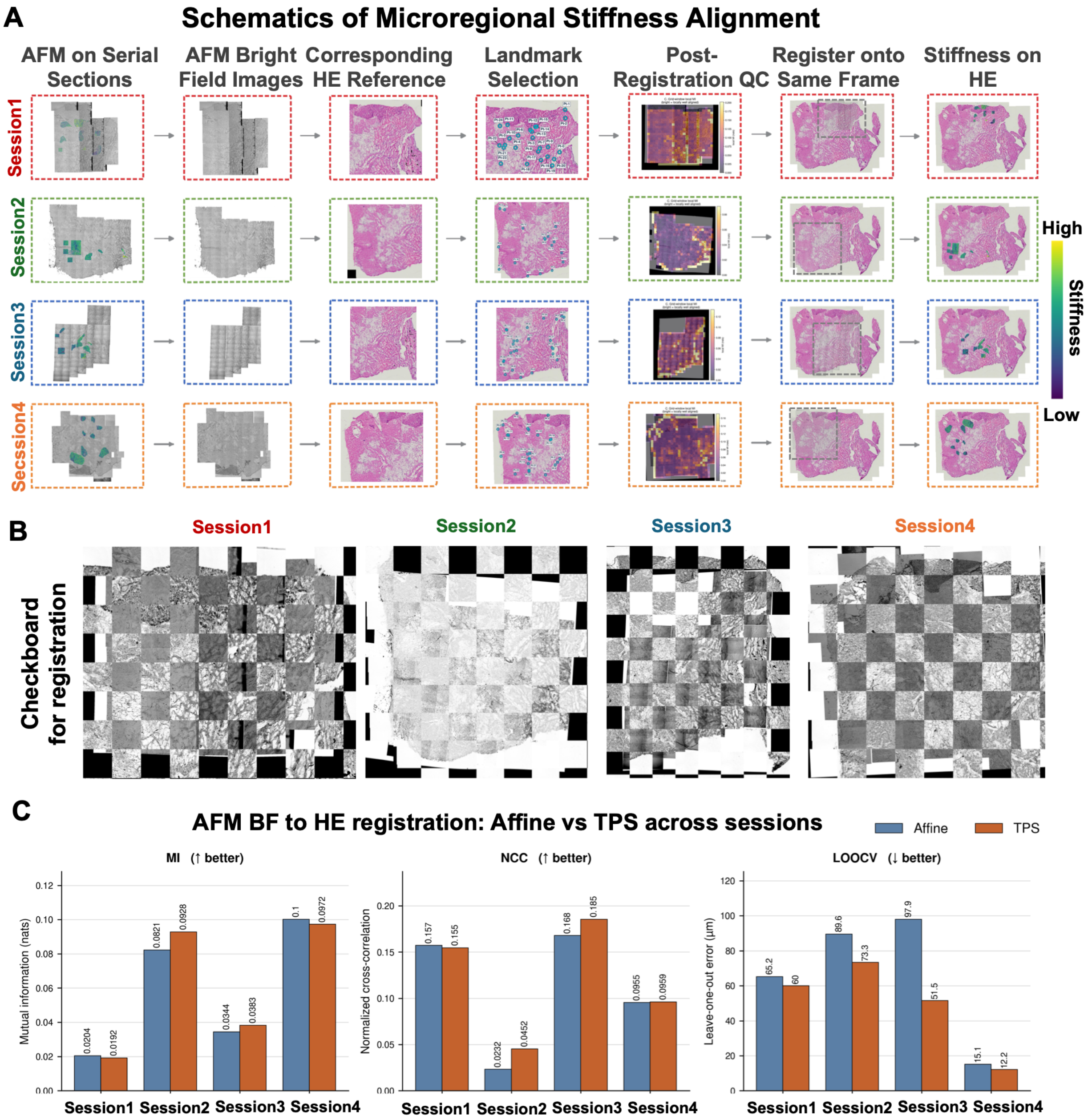


**Supplementary Figure 6. Registration of microregional AFM stiffness maps to histology in explanted human failing myocardium.** **(A)** Registration workflow for AFM indentation acquisitions in Sessions 1–4 on serial sections from Heart 1. AFM sampling locations were mapped onto bright-field images and aligned to a common H&E reference using anatomical landmarks and thin-plate spline (TPS) transformations. Post-registration quality control and stiffness overlays are shown. Colors indicate relative stiffness; dashed borders distinguish sessions. **(B)** Checkerboard overlays of registered AFM bright-field and H&E images for visual assessment of anatomical correspondence. **(C)** Comparison of affine and TPS registration using mutual information (MI), normalized cross-correlation (NCC), and leave-one-out cross-validation (LOOCV) landmark error. Higher MI and NCC indicate greater image agreement; lower LOOCV error indicates better prediction of held-out landmark positions. Section order and separation from the H&E reference are provided in Supplementary Table 4.

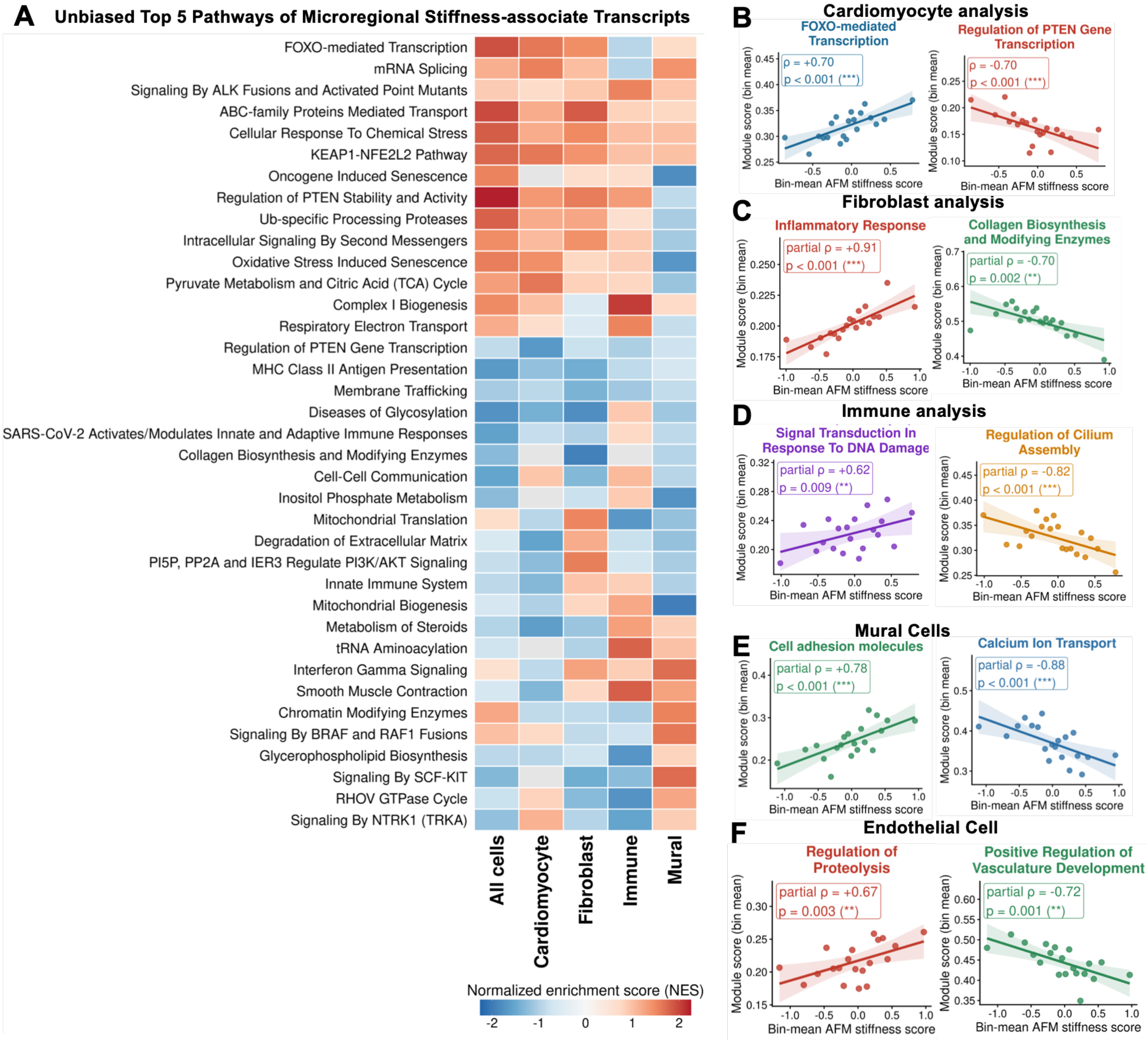


**Supplementary Figure 7. Associations between local stiffness and cell-type-resolved transcriptional programs.** **(A)** Pathway enrichment associated with local stiffness in the pooled population and individual cell populations. **(B–F)** Associations between local stiffness and selected pathway scores in cardiomyocytes **(B)**, fibroblasts **(C)**, immune cells **(D)**, mural cells **(E)**, and endothelial cells **(F)**. Positive and negative associations indicate covariation with stiffness.

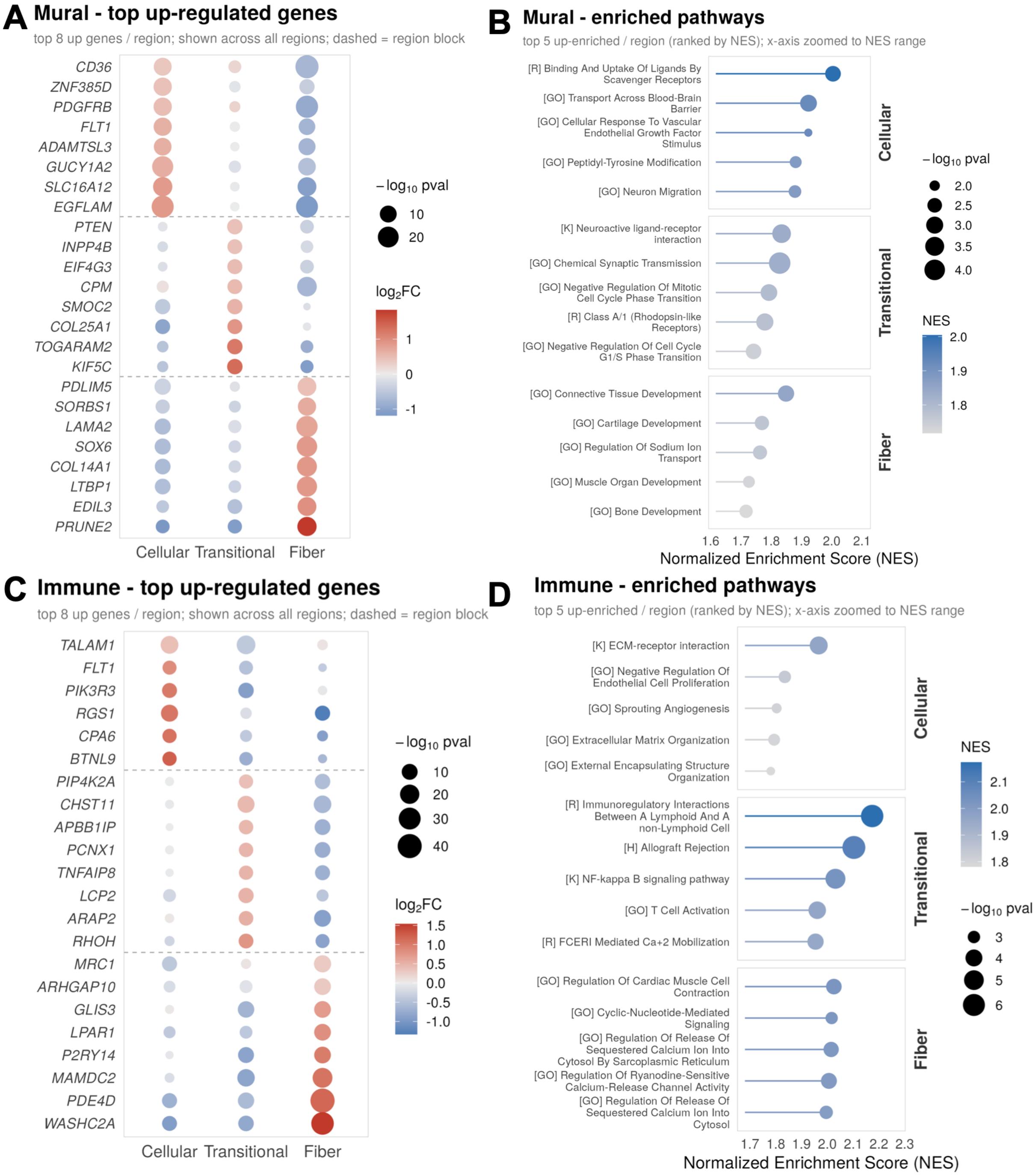


**Supplementary Figure 8. Regional transcriptional programs in mural and immune cells. (A, B)** Regionally enriched genes **(A)** and pathways **(B)** in mural cells. **(C, D)** Regionally enriched genes **(C)** and pathways **(D)** in immune cells.

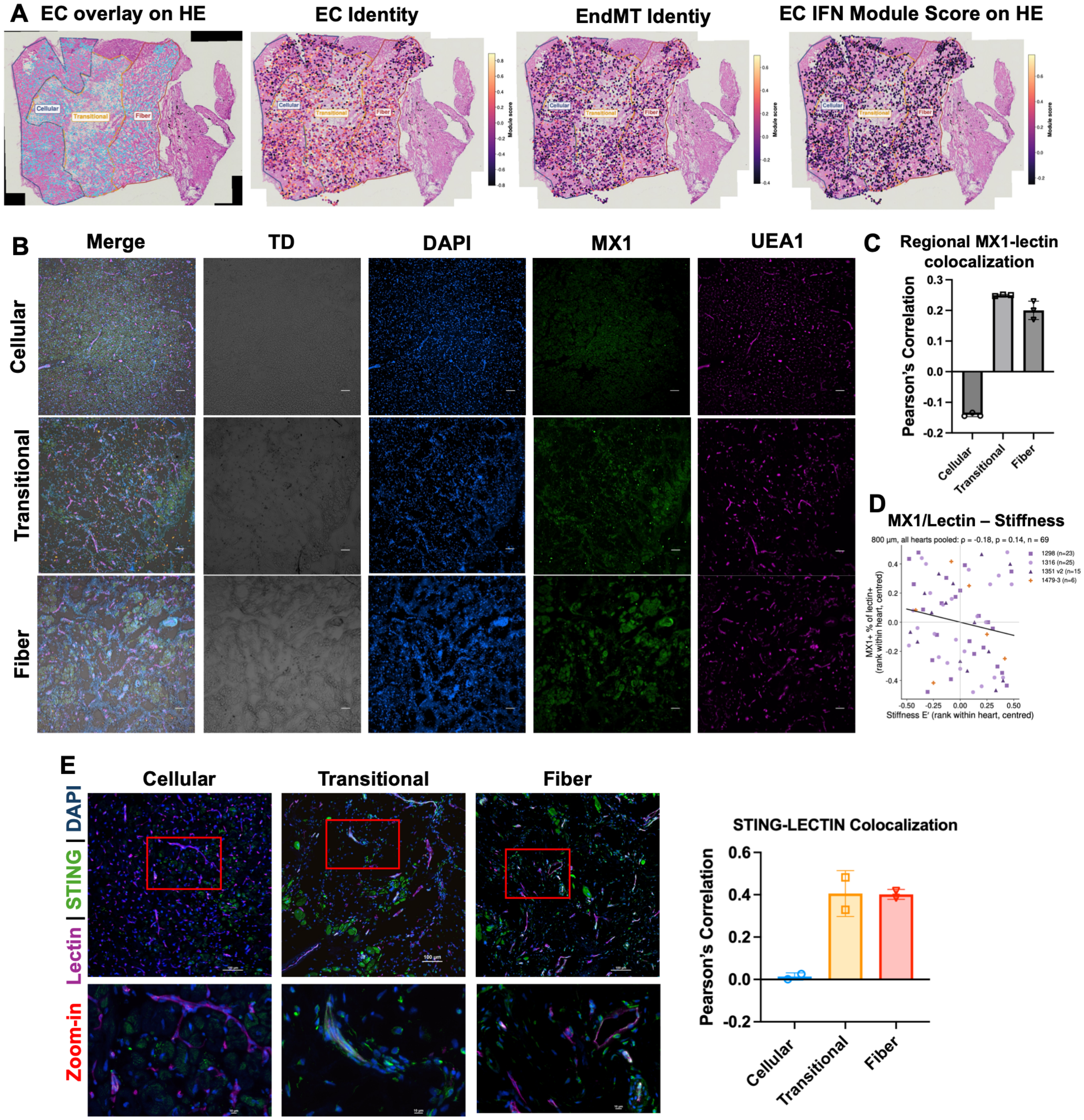


**Supplementary Figure 9. Endothelial interferon-related programs and protein localization in human failing myocardium. (A)** Spatial overlays of transcriptomically annotated endothelial cells, endothelial identity scores, endothelial-to-mesenchymal transition (EndMT) scores, and endothelial interferon (IFN) module scores on H&E. **(B, C)** Representative immunofluorescence images and quantification of MX1–lectin colocalization. **(D)** Association between MX1–lectin colocalization and tissue stiffness across the analyzed fibrotic heart specimens (n=4). **(E)** Representative STING and lectin staining in fibrotic human myocardium and colocalization analysis.

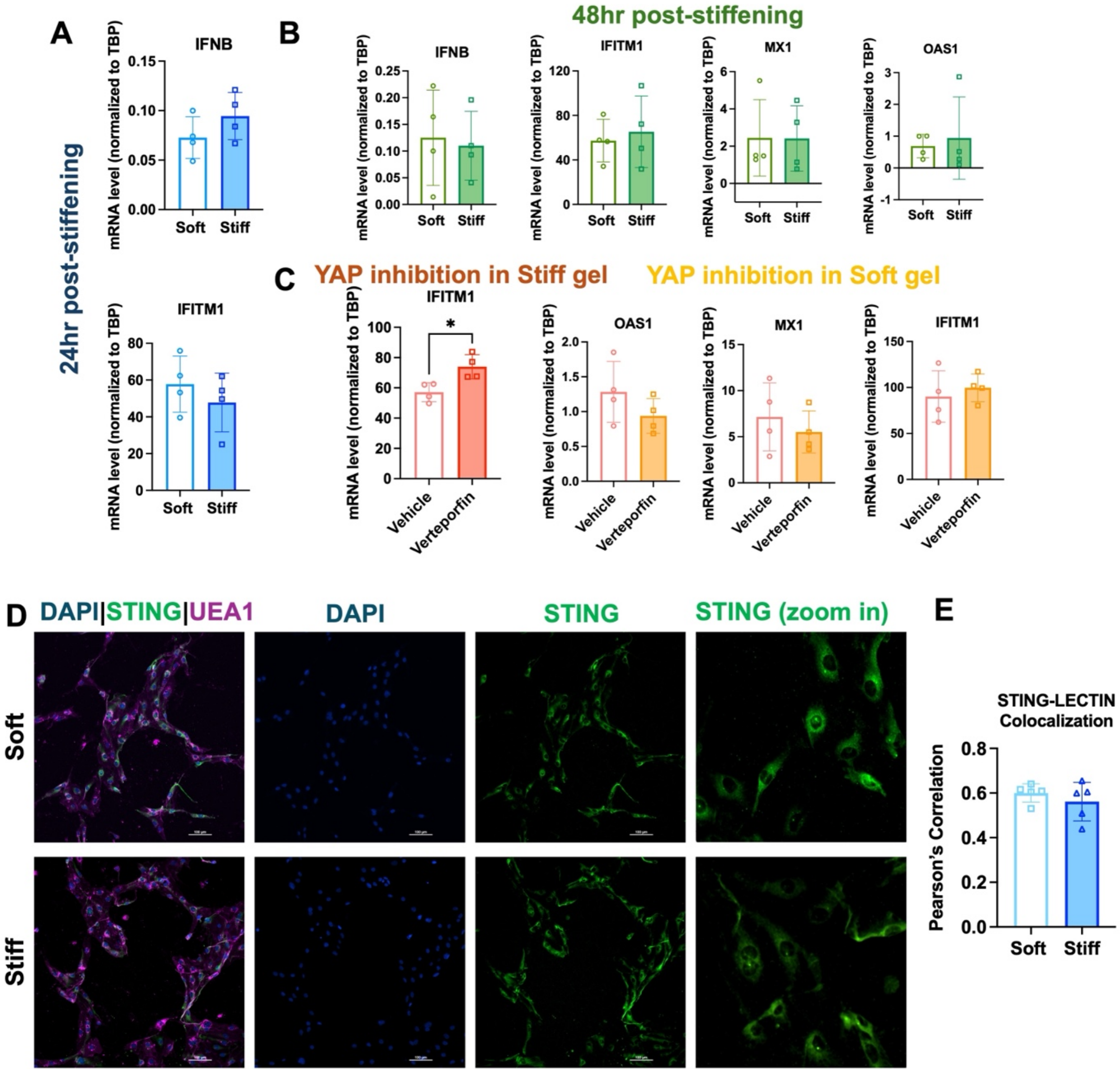


**Supplementary Figure 10. Endothelial interferon-related responses in photostiffening hydrogels.**
**(A)** qPCR measurements of IFNB1 and IFITM1 in endothelial cells cultured in soft and stiff hydrogels at 24 h after stiffening. **(B)** IFNB1, IFITM1, MX1, and OAS1 expression at 48 h after stiffening. **(C)** Expression of selected interferon-stimulated genes in soft and stiffened hydrogels following vehicle or verteporfin treatment. Transcript levels were normalized to TBP. **(D)** Representative staining for DAPI, STING, and UEA I lectin in endothelial colony-forming cells (ECFCs) cultured in soft and stiffened hydrogels, with enlarged STING views. **(E)** STING–lectin colocalization quantified using Pearson’s correlation coefficient.
